# Evidential Graph Neural Networks for Explainable and Uncertainty-Aware Thermostability Prediction

**DOI:** 10.64898/2026.12.09.771351

**Authors:** David Sjöberg, Lucien Koenekoop, Johan Åqvist, Hugo Gutiérrez-de-Terán

## Abstract

Predicting how mutations change protein stability is central to protein engineering and variant interpretation. Recent deep-learning predictors achieve high accuracy using pretrained embeddings, yet most neither quantify confidence nor explain which physical interactions drive predictions. We present GUESSER, an evidential graph neural network predicting stability changes and uncertainty for single and double mutations from explicit physicochemical and energetic descriptors of local protein structure. Across benchmarks, GUESSER approaches pretrained single-mutant predictors while matching double-mutant accuracy on MegaScale and capturing close-contact epistasis. For single mutations, uncertainty ranks errors, cuts false positives when selecting neutral or stabilizing variants, and maps error-prone positions onto 3D structure; across single and double mutations, protein-averaged uncertainty flags poorly ranked targets. Attributing both predictions and uncertainty reveals burial-dependent rules for hydrophobicity, cavity formation, and charge burial, with lower confidence where these rules are less decisive. Predictive confidence and physical attribution make stability predictions and their limits interpretable.

## 1 Introduction

Thermodynamic folding stability is a fundamental property of proteins: missense mutations that shift folding stability are linked to a wide range of diseases (*1, 2*), while engineering more stable variants is central to industrial and therapeutic applications (*3*). These shifts are quantified by the change in folding free energy ΔΔ*G* = Δ*G*_mt_ − Δ*G*_wt_ (here ΔΔ*G* > 0 denotes destabilization and ΔΔ*G* < 0 stabilization). When multiple mutations are combined, non-additive interactions (epistasis) can cause stability changes to depart from the sum of the individual effects (*4, 5*).

Experimental mutagenesis underpins our understanding of stability landscapes but remains too slow and costly for exhaustive screening. Computational predictors therefore span physics-based simulations (*6, 7*), empirical energy functions (*3, 8*), statistical potentials (*9, 10*), and, increasingly, machine-learning and deep-learning models (*4, 11–13*). Among these, graph neural networks (GNNs) naturally capture local protein structure (*12*), and pretrained protein language models (PLMs) (*14*) combined with inverse-folding models (*15*) represent the current state of the art in stability prediction (*4, 13, 14*). Yet relatively few methods model multiple mutations directly (*4, 13*), leaving single-site predictors unable to capture epistatic effects. In addition, most deep-learning predictors are deterministic black boxes: they return a point estimate without indicating how much it can be trusted or which physical features drive it.

The need for predictions that are both trusted and understood is shared across scientific domains (*16*). Uncertainty quantification (UQ) (*17, 18*) has often relied on Bayesian approximations (*19*), whereas evidential deep learning (EDL) estimates uncertainty in a single forward pass (*20*), provided it is carefully validated and calibrated (*21*). In parallel, explainable AI (XAI) methods (*22*), widely developed in computer vision via gradient-based attribution (*23–25*), have been extended to molecular graphs using integrated gradients (IG) (*26*) to highlight influential atoms and interactions (*27, 28*). In protein stability prediction, however, such attributions remain largely unexplored and require interpretable physical inputs rather than opaque latent embeddings.

Here we introduce GUESSER (Graph network for Uncertainty-aware, Explainable Stability Shifts from Evidential Regression), an evidential graph neural network that predicts ΔΔ*G* and its uncertainty for both single and double mutations from explicit physicochemical descriptors and MadraX energy terms (*29*). Inspired by the spherical boundary conditions used in our lab’s free energy perturbation (FEP) protocols (*7,30*), GUESSER encodes only the local structural environment around each mutated site, naturally representing distant double mutations as disjoint subgraphs and nearby pairs as a single shared graph. By pairing evidential regression with integrated gradients on interpretable descriptors, the framework attributes both predicted stability and predicted uncertainty back to individual residues and biophysical features. Across single- and double-mutation benchmarks, we evaluate where GUESSER matches or trails black-box predictors, where its calibrated uncertainty improves practical decision-making, and which learned biophysical rules govern both predictions and model confidence.

## 2 Results

### 2.1 Local evidential graphs for single and double mutations

GUESSER predicts mutation-induced stability changes together with their uncertainty for both single and double substitutions within a single model (Fig. 1A). Rather than encoding the full protein, it builds a local graph on the wild-type structure from all residues within 9 Å of each mutated site, with edges capturing inter-residue distance and side-chain orientation (Methods). Each node carries 23 interpretable features: 11 amino-acid properties (such as volume, hydrophobicity, and hydrogen-bonding capacity), wild-type solvent accessibility, and 11 per-residue energy terms computed with MadraX (*29*) (Table S2). Wild-type features and their mutation-induced changes are encoded together by a graph attention network alongside a linear MadraX prior and, for multiple mutations, an interaction branch. Double mutants are thus predicted directly, as one shared graph when their 9 Å neighborhoods overlap, or two separate subgraphs when far apart (Fig. 1B). An evidential head (*20*) outputs both the predicted ΔΔ*G* (*μ*) and its epistemic (*σ_e_*) and aleatoric (*σ_a_*) uncertainty in one forward pass (Section 4.4), while integrated gradients attribute *μ* and log *σ_e_* back to residues and features (Section 4.7).

**Figure 1:**
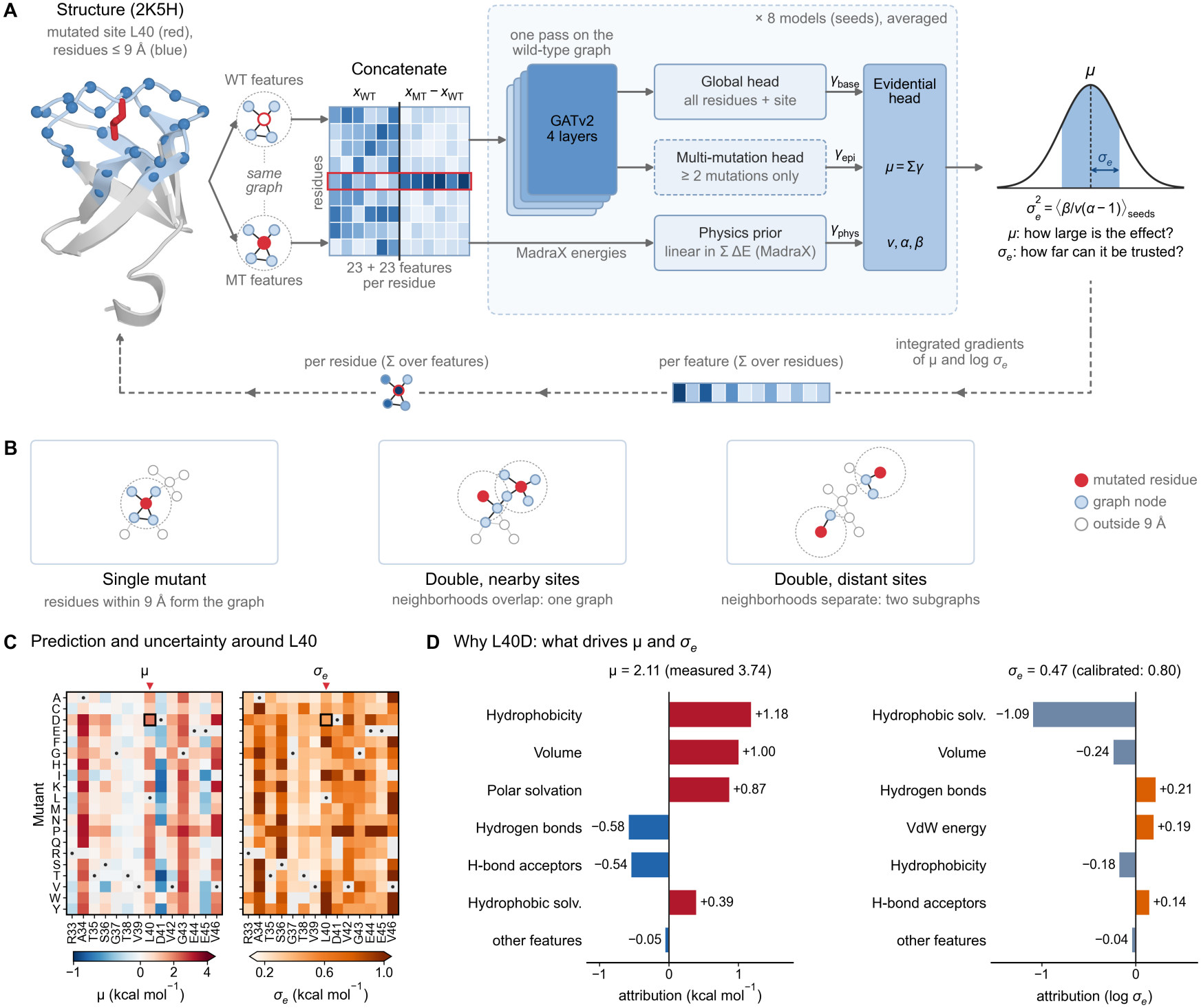
Local physics-informed evidential GNN for single and double mutations. (**A**) Residues within 9 Å of mutated site L40 (red sticks; 27 graph nodes as blue C*α* spheres) in 2K5H (NMR model 1) form wild-type (WT) and mutant (MT) graphs on identical topology (23 descriptors per node). Concatenated [**x**_WT_, **x**_MT_ − **x**_WT_] node features pass through four GATv2 layers into a global head (*γ*_base_) and, for ≥ 2 mutations, a multi-mutation head (*γ*_epi_), alongside a linear MadraX energy prior (*γ*_phys_). An evidential NIG head predicts *μ* = *Σ γ* and epistemic variance 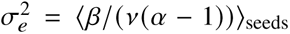 across eight seeds. Integrated gradients attribute *μ* and log *σ_e_* from the null mutation (**x**_MT_ − **x**_WT_ = **0**) to features and residues (dashed path). (**B**) Subgraph topologies for a single mutant, a close double mutant (overlapping 9 Å neighborhoods, one graph), and a distant double mutant (separate neighborhoods, two subgraphs). (**C**) Predicted *μ* and uncalibrated *σ_e_* across positions R33–V46 of 2K5H (253 variants; dots, wild-type residue; triangle, L40; box, L40D; grey, unmeasured). (**D**) Per-feature attributions for L40D (*μ* = 2.11 kcal mol^−1^, measured 3.74; raw *σ_e_* = 0.47 kcal mol^−1^, calibrated *s*^∗^*σ_e_* = 0.80), showing top six features plus summed remainder (Δ*μ* = +2.28 kcal mol^−1^ from *μ*_null_ = −0.17; Δ log *σ_e_* = −1.00).

We trained an eight-model ensemble on 186,617 single and 85,253 double mutations from MegaScale (*31*) using the homology-clustered splits of ThermoMPNN-D (*4*), reserving the validation set for early stopping and fitting a single calibration factor (*s*^∗^ = 1.71; Eq. 2). Averaging the eight seeds improved test correlation from *r* = 0.691±0.004 to 0.71 on singles and from 0.52±0.04 to 0.54 on doubles. Ablations showed that MadraX energy terms are essential alongside amino-acid features and that joint training on singles and doubles drives double-mutant performance without hurting singles, whereas the standalone physics prior and interaction branch had minor effects (Extended Data Fig. 2; Table S5).

Figure 1C,D shows what GUESSER outputs across positions 33–46 of the test protein 2K5H. Buried sites such as L40 show both stronger predicted destabilization and higher uncertainty than exposed residues (Fig. 1C). For the illustrative buried substitution L40D, attributions trace the destabilizing prediction (*μ* = +2.11 kcal mol^−1^) to lost hydrophobicity, reduced side-chain volume, and unfavorable polar solvation. At the same time, the strong hydrophobic-solvation signal lowers log *σ_e_*, making the model more confident in this clear core disruption than in a typical mutation at the same position (Fig. 1D).

### 2.2 Predictive accuracy and close-contact epistasis

We benchmarked GUESSER across four single-mutation ΔΔ*G* datasets (MegaScale-S (*12, 31*), FireProt-HF (*32*), SSYM (*33*), and S669 (*34*)), two double-mutation ΔΔ*G* datasets (MegaScale-D and PTMUL-D (*4, 10, 13, 32*)), and six double-mutant deep mutational scanning (DMS) fitness assays (*4, 35*) (Table 1). On single mutations, GUESSER outperformed Rosetta and FoldX on MegaScale-S (*r* = 0.71, RMSE = 0.75 kcal mol^−1^; Fig. 2A) and FireProt-HF (*r* = 0.57), and matched them on SSYM (*r* = 0.66; reverse mutations are examined in Discussion). Correlation trailed pretrained ThermoMPNN (*12*) by 0.04–0.08 on those three sets and by 0.13 on S669 (*r* = 0.30 vs. 0.43), and similarly trailed predictors that combine pretrained sequence and structure generative models such as SPURS (*36*) (median per-protein *ρ* = 0.73 on MegaScale vs. 0.77 for ThermoMPNN and 0.83 for SPURS), which reflects a modest accuracy trade-off for replacing pretrained sequence and structure embeddings with 23 explicit biophysical descriptors.

**Figure 2:**
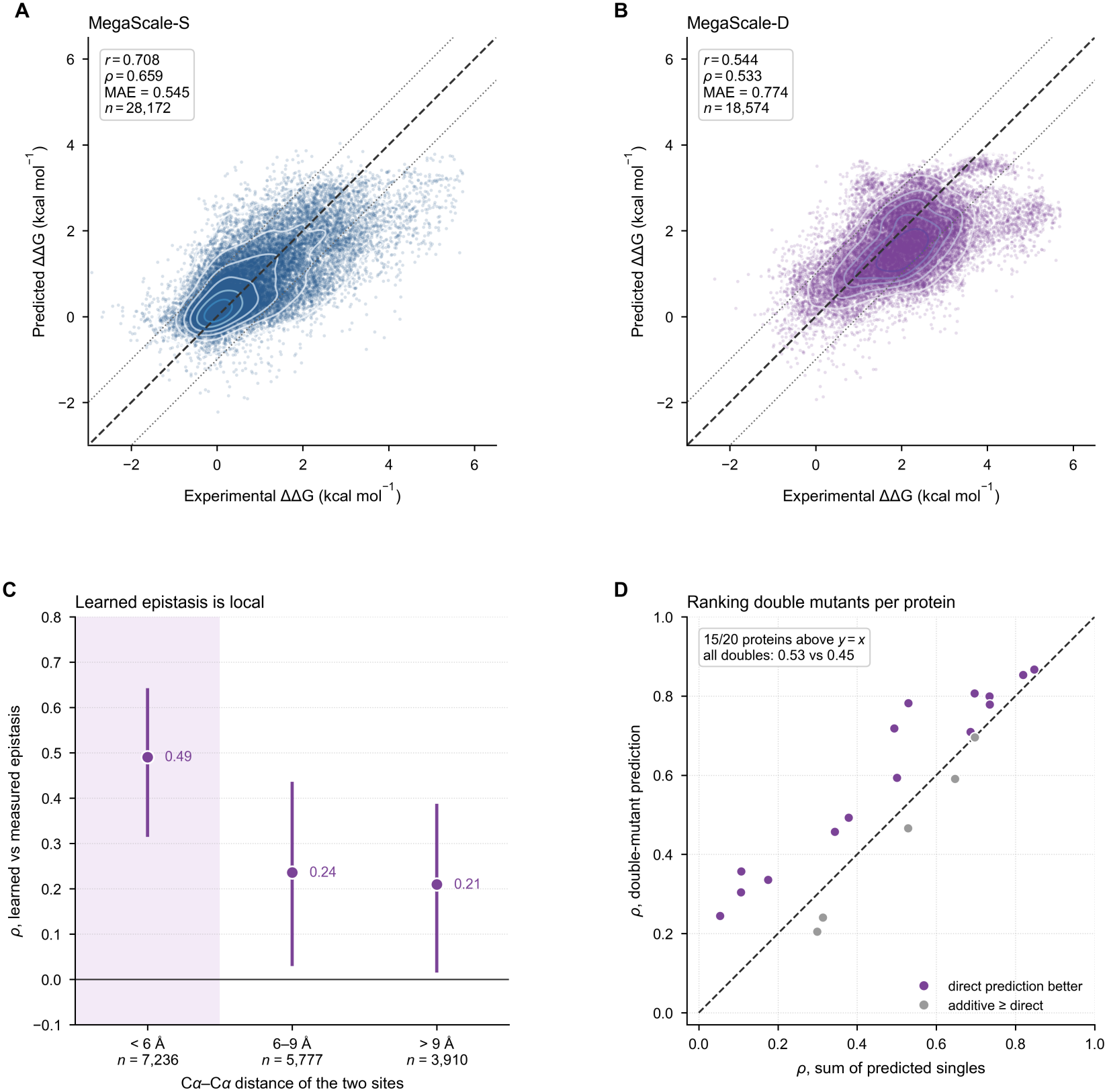
Predictive accuracy and close-contact epistasis on MegaScale. (**A**,**B**) Predicted versus experimental ΔΔ*G* for (**A**) single (*n* = 28,172) and (**B**) double (*n* = 18,574) forward mutations on the held-out MegaScale test sets (eight-model ensemble; contours, point density; dashed line, *y* = *x*; dotted lines, ±1 kcal mol^−1^). (**C**) Spearman correlation *ρ* between predicted (*E*_calc_) and experimental (*E*_exp_) non-additivity stratified by C*α*–C*α* distance across 16,923 double mutants with measured singles (66 site pairs: 27, 24, and 15 per bin; error bars, 95% site-pair bootstrap CIs; shading, < 6 Å). (**D**) Per-protein Spearman *ρ* with experimental ΔΔ*G_AB_* for GUESSER’s direct double-mutant prediction versus the sum of its single-mutant predictions across 20 MegaScale-D proteins (purple, direct higher, 15/20; grey, additive equal or higher; dashed line, *y* = *x*).

**Table 1:** Benchmark datasets and performance compared with published methods. Pearson (*r*) and Spearman (*ρ*) correlation and RMSE (kcal mol^−1^) between predicted and experimental values for forward mutations. This work: eight-model ensemble. Published values are as reported by ThermoMPNN (*12*) (single mutations; their Tables 2 and 3, including Rosetta and FoldX) and ThermoMPNN-D (*4*) (double mutations; their final three-model ensemble in Table 1, and Table 2 for the DMS assays). Additive, sum of the ThermoMPNN single-mutant predictions (*4*). For the DMS assays, which measure fitness rather than ΔΔ*G*, only *ρ* is reported, averaged over the six assays (Table S3; Mutate Everything is also included there); ThermoMPNN-D, Rosetta and FoldX are shown as double-mutant (epistatic) models. RMSE values for Rosetta and FoldX are given in (*4*). –, not reported. *^a^*Published values were evaluated on the full test set of 28,312 variants: 140 variants were dropped due to homology between the single and double mutant sets. *^b^*Model retrained on a homolog-filtered MegaScale set. *^c^*From five-fold cross-validation over the full MegaScale double-mutant set (127,476 variants), not the test split.

|  |  | GUESSER |  |  | ThermoMPNN |  |  | Additive | Rosetta |  | FoldX |  |
| Dataset | *n* | *r* | *ρ* | RMSE | *r* | *ρ* | RMSE | *ρ* | *r* | *ρ* | *r* | *ρ* |
|---|---|---|---|---|---|---|---|---|---|---|---|---|
| *Single mutations,* ΔΔ*G* |  |  |  |  | *ThermoMPNN* |  |  |  |  |  |  |  |
| MegaScale-S<sup>*a*</sup> | 28,172 | 0.71 | 0.66 | 0.75 | 0.75 | 0.73 | 0.71 |  | 0.53 | 0.56 | 0.40 | 0.57 |
| FireProt-HF | 2,578 | 0.57 | 0.56 | 1.63 | 0.65 | 0.66 | 1.55 |  | 0.45 | 0.52 | 0.43 | 0.57 |
| SSYM | 342 | 0.66 | 0.63 | 1.23 | 0.72 | – | 1.12 |  | 0.69 | – | 0.63 | – |
| S669 | 669 | 0.30 | 0.31 | 1.65 | 0.43<sup>*b*</sup> | – | 1.52<sup>*b*</sup> |  | 0.39 | – | 0.22 | – |
| *Double mutations,* ΔΔ*G* |  |  |  |  | *ThermoMPNN-D* |  |  |  |  |  |  |  |
| MegaScale-D | 18,574 | 0.54 | 0.53 | 0.99 | 0.54 | 0.55 | 1.07 | 0.59<sup>*c*</sup> | – | – | – | – |
| PTMUL-D | 536 | 0.42 | 0.44 | 2.06 | 0.57 | 0.59 | 1.95 | – | – | – | – | – |
| *Double mutations, fitness (DMS)* |  |  |  |  | *ThermoMPNN-D* |  |  |  |  |  |  |  |
| DMS, six assays | 74,598 | – | 0.31 | – | – | 0.23 | – | 0.33 | – | 0.31 | – | 0.39 |

On double mutations, GUESSER matched ThermoMPNN-D in correlation on MegaScale-D (*r* = 0.54, *ρ* = 0.53; Fig. 2B) with a lower RMSE (0.99 vs. 1.07 kcal mol^−1^). On PTMUL-D, it outperformed unaugmented ThermoMPNN-D (*r* = 0.42 vs. 0.36) but trailed the final model trained with stabilizing-biased thermodynamic-cycle augmentation (*r* = 0.57) (*4*). Across the six DMS fitness assays, GUESSER reached mean *ρ* = 0.31, exceeding direct ThermoMPNN-D (0.23; higher on four of six assays, Table S3) and matching direct Rosetta (0.31), while trailing additive ThermoMPNN (0.33) and direct Mutate Everything (0.35) and FoldX (0.39; additive scores in Table S3).

To test whether GUESSER learns non-additive interactions beyond simple summation (*4*), we analyzed the 16,923 MegaScale-D doubles (91%) with both constituent singles measured. Experimental double-mutant effects correlated with ΔΔ*G_A_* + ΔΔ*G_B_* (*ρ* = 0.76; Extended Data Fig. 1A) but showed strong negative non-additivity (*E*_exp_ = ΔΔ*G_AB_*_,exp_ − ΔΔ*G_A_*_,exp_ − ΔΔ*G_B_*_,exp_; *ρ* = −0.67 with the sum), reflecting both limited domain stability and the assay’s [−1, 5] kcal mol^−1^ dynamic range (*4, 31, 37*) (in-range check in Extended Data Fig. 1A). Predicted non-additivity (*E*_calc_ = *μ_AB_* − *μ_A_* − *μ_B_*) tracked *E*_exp_ overall (*ρ* = 0.34; Extended Data Fig. 1B) and peaked for residues in close contact: *ρ* = 0.49 (95% CI [0.31, 0.64]) for C*α*–C*α* < 6 Å, versus 0.24 ([0.03, 0.44]) at 6–9 Å and 0.21 ([0.01, 0.39]) beyond 9 Å (Fig. 2C). Controlling for ΔΔ*G_A_*_,exp_ + ΔΔ*G_B_*_,exp_ confirmed that distant signal reflects global saturation (*ρ*_partial_ = 0.02 at 6–9 Å and 0.12 at > 9 Å, CIs spanning zero), whereas pair-specific coupling persists below 6 Å (*ρ*_partial_ = 0.28, [0.08, 0.49]), where local neighborhoods merge and share MadraX terms. Direct double-mutant prediction also outperformed summing GUESSER’s own singles (*ρ* = 0.53 vs. 0.45; higher in 15/20 proteins, Fig. 2D), modeling single and epistatic double mutations with one set of weights even though summing ThermoMPNN’s stronger singles reaches higher overall correlation (*ρ* = 0.59 in cross-validation (*4*)). Because accuracy drops markedly from single to double mutations and varies across benchmarks, we next tested whether GUESSER’s evidential uncertainty identifies when individual predictions can be trusted.

### 2.3 Calibration and error rejection

A useful uncertainty estimate should satisfy two criteria: it should rank predictions by their expected error, and its magnitude should match the observed error. Alongside aleatoric uncertainty (*σ_a_*) and epistemic uncertainty (*σ_e_*), we evaluated the unitless inverse total evidence (1/Φ; Section 4.4) (*20*) by how well each measure ranks prediction errors using the area under the confidence-oracle error curve (AUCO, where 0 is perfect ranking and 1 is random; Section 4.6) (*17, 18*). For single mutations, 1/Φ ranked errors slightly better than *σ_e_* on all four benchmarks (AUCO 0.52 vs. 0.56 on MegaScale-S and 0.56 vs. 0.64 on FireProt-HF), whereas *σ_a_* ranked them poorly (AUCO 0.81–0.92; Table S6). For double mutations, all three measures were near or worse than random (AUCO 0.89–1.04). Because 1/Φ is unitless and only useful for ranking, we use *σ_e_* (in kcal mol^−1^) as our main uncertainty measure.

To check whether the size of *σ_e_* matches the size of the error, we compared RMSE against the root-mean variance 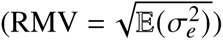 across deciles of *σ_e_* and computed the expected normalized calibration error (ENCE; Eq. 4) (*38*). Uncalibrated, *σ_e_* underestimated the error on both single and double mutations (Fig. 3A, dotted curves). Scaling *σ_e_* by a single factor fitted on the validation set (*s*^∗^ = 1.71; Eq. 2) lowered ENCE from 1.06 to 0.31 on MegaScale-S, where RMSE rose steadily with RMV along *y* = *x*, and from 2.39 to 0.99 on MegaScale-D, where RMSE changed little across bins (0.89–1.08 kcal mol^−1^). Across the external single-mutant benchmarks, observed RMSE still rose 1.7–2.4-fold from the lowest to highest *σ_e_* decile, although the MegaScale-fitted factor *s*^∗^ = 1.71 underestimated absolute error scale on the higher-RMSE literature compilations (ENCE 0.53 on SSYM, 1.12 on S669, and 1.17 on FireProt-HF; Table S6). Compared with the eight-seed ensemble spread SD(*γ_s_*), evidential *σ_e_* calibrated better on single mutations (ENCE 0.31 vs. 0.37); on double mutations, SD(*γ_s_*) reached a lower ENCE (0.36 vs. 0.99) although its binned RMSE remained similarly flat and neither measure meaningfully ranked double-mutant errors (Extended Data Fig. 3).

**Figure 3:**
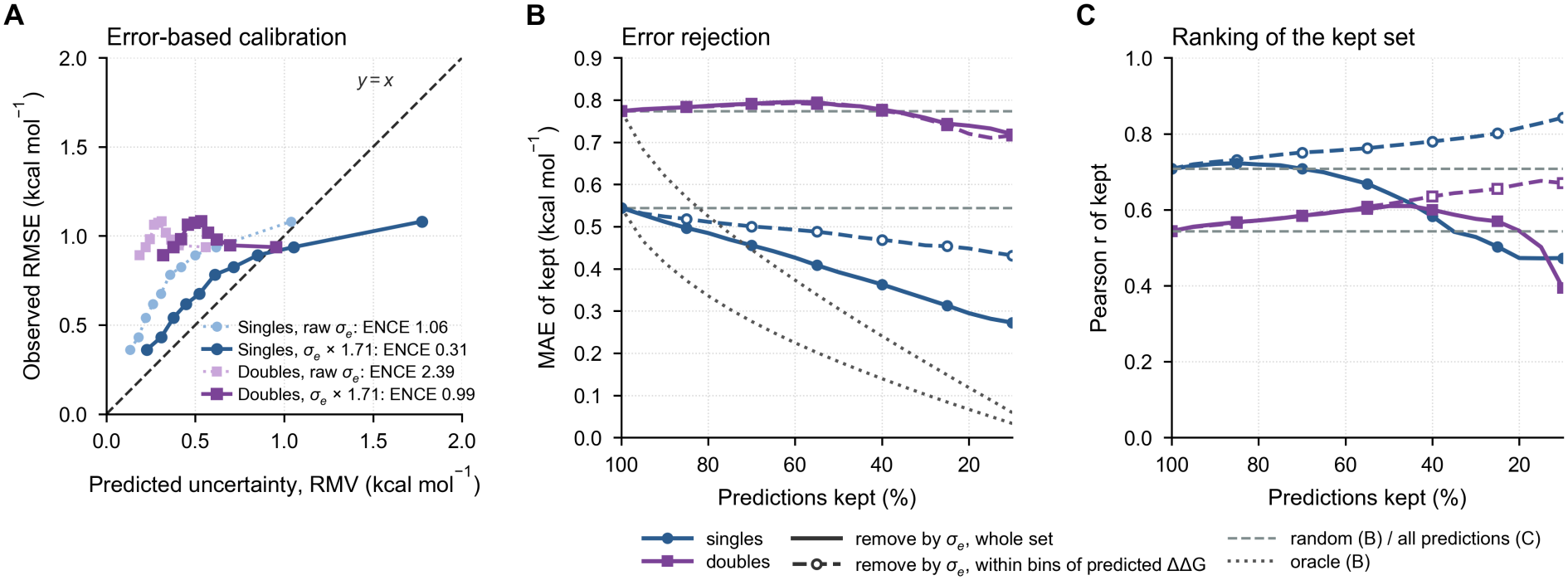
Calibration and error rejection on MegaScale. Single (blue, *n* = 28,172) and double (purple, *n* = 18,574) forward mutations on the MegaScale test sets, eight-model ensemble. (**A**) Error-based calibration: observed RMSE against root-mean variance (RMV) across deciles of *σ_e_*, shown raw (dotted) and scaled by the validation factor *s*^∗^ = 1.71 (solid; dashed line, *y* = *x*). (**B**) MAE of kept predictions as high-*σ_e_* variants are removed over the whole set (solid) or within bins of predicted ΔΔ*G* (dashed), compared with random removal (grey dashed) and oracle removal (grey dotted; top, doubles; bottom, singles). (**C**) Pearson *r* of the kept predictions under whole-set versus within-bin filtering (grey dashed lines, full-set *r* of 0.71 and 0.54).

Removing the least confident single-mutant predictions lowered MAE monotonically (AUCO 0.56; MAE 0.55 to 0.27 kcal mol^−1^ at 10% kept; Fig. 3B, solid blue). However, *σ_e_* correlates with the size of the predicted shift (*ρ*(*σ_e_*, |*μ*|) = 0.59), so global filtering mostly removes large effects and leaves near-neutral mutations (at 50% retention, 77% of kept predictions lie within ±0.5 kcal mol^−1^ and only 3% lie in 1.5–3 kcal mol^−1^). As a result, Pearson *r* of the kept set fell from 0.71 to 0.47 at 10% retention under global filtering (Fig. 3C, solid blue). When we instead removed the same fraction of high-*σ_e_* predictions within bins of predicted ΔΔ*G*, MAE still decreased steadily (Fig. 3B, dashed blue) and Pearson *r* rose from 0.71 to 0.77 at 50% retention and 0.84 at 10% (Fig. 3C, dashed blue). Within-bin MAE reductions at 50% retention were largest for predicted stabilizing (31%, *n* = 284) and near-neutral (21%) mutations, and small for strongly destabilizing predictions (Extended Data Fig. 4A). Within-bin filtering transferred to FireProt-HF (*r* rising from 0.57 to 0.64 at 50% kept, 95% CI of Δ*r* [+0.02, +0.12], and 0.75 at 10%, with MAE reduced by 6–16%), whereas SSYM and S669 were too small for five-bin stratification (Δ*r* CIs spanning zero; Table S6).

For double mutants, filtering by *σ_e_* did not lower the overall or per-bin MAE (Fig. 3B; Extended Data Fig. 4B), because the correlation between *σ_e_* and error within each protein was weak (mean *ρ* = 0.12; positive in 14/20 proteins compared with 28/28 for singles). Still, within-bin filtering on MegaScale-D raised double-mutant correlation from *r* = 0.54 to 0.62 at 50% retention (Fig. 3C, dashed purple; mean per-protein *r* from 0.59 to 0.64; not observed on the smaller PTMUL-D set, Table S6). For singles, *σ_e_* ranks errors across benchmarks and matches their magnitude on the assay scale it was calibrated on, while for doubles on MegaScale-D it identifies better-ranked subsets without tracking error magnitudes.

### 2.4 Practical utility across variants, proteins, and positions

We next tested how *σ_e_* helps in three practical settings: selecting variants for experimental testing, flagging poorly predicted proteins, and mapping error-prone positions within a protein (Fig. 4).

**Figure 4:**
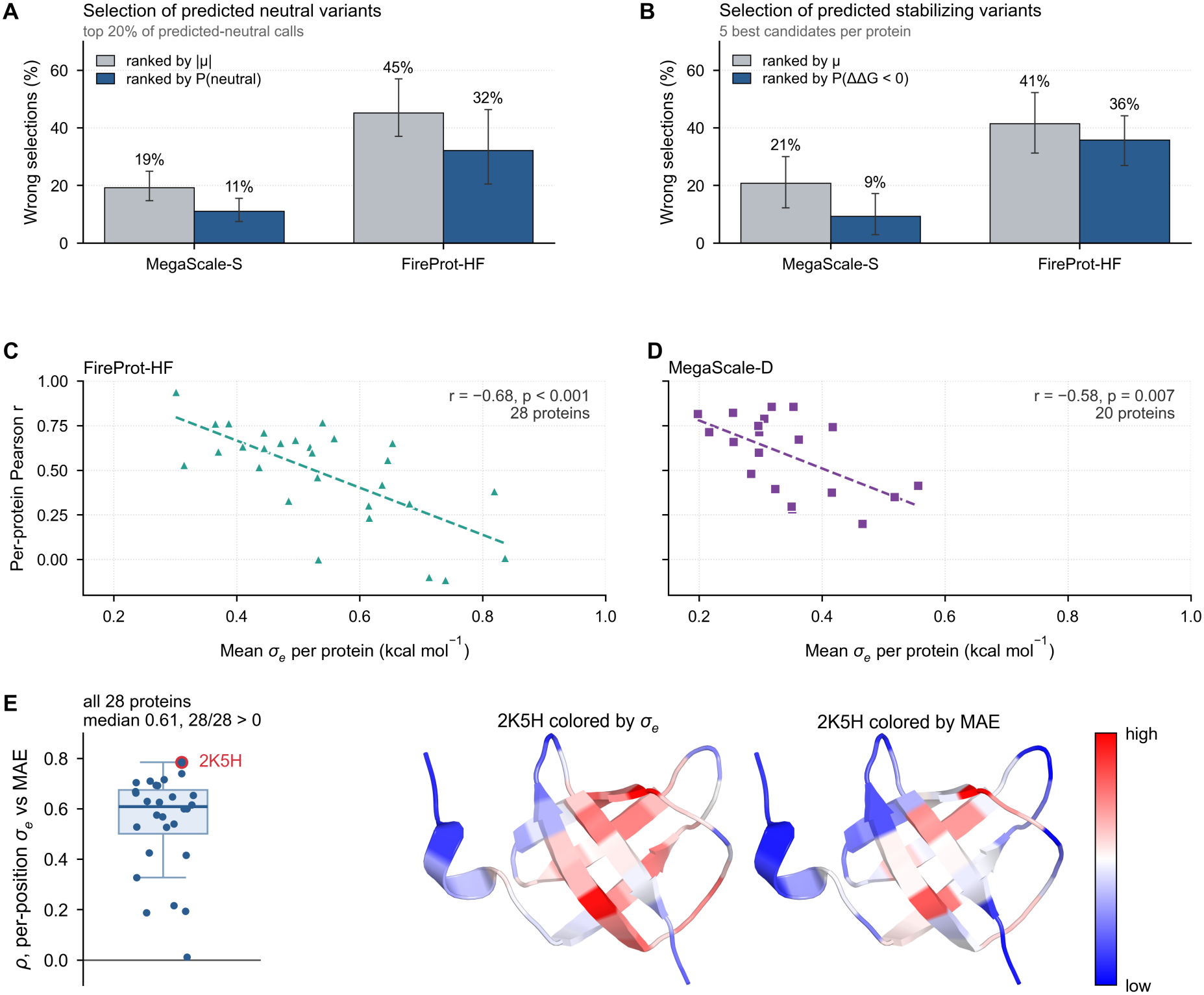
Practical utility of epistemic uncertainty across variants, proteins, and positions. Forward mutations, eight-model ensemble. (**A**) Wrong (non-neutral, |ΔΔ*G*_exp_| ≥ 0.5 kcal mol^−1^) selections among the top 20% of predicted-neutral single mutants (|*μ*| < 0.5 kcal mol^−1^), ranked by |*μ*| (grey) or calibrated *P*_neutral_ (blue). (**B**) Wrong (destabilizing, ΔΔ*G*_exp_ ≥ 0.5 kcal mol^−1^) picks among the five highest-ranked candidates per protein, ranked by *μ* (grey) or calibrated *P*(ΔΔ*G* < 0) (blue). Error bars in A and B, 95% protein-cluster bootstrap CIs (1,000 resamples); paired differences (MegaScale-S, FireProt-HF): −8 ([−11, −5]) and −13 ([−20, −6]) percentage points in A, and −11 ([−19, −5]) and −6 ([−10, −1]) in B. (**C**,**D**) Mean *σ_e_* versus per-protein Pearson *r* for proteins with ≥ 15 variants in (**C**) FireProt-HF (*n* = 28) and (**D**) MegaScale-D (*n* = 20); dashed lines, least-squares fits. (**E**) Per-position Spearman *ρ* between *σ_e_* and MAE across all 28 MegaScale-S proteins (left; median 0.61, 28/28 > 0; 2K5H ringed) and 2K5H structure colored by per-position *σ_e_* and MAE (three-residue rolling mean, scaled 0–1; unsmoothed *r* = 0.79, *ρ* = 0.79).

For variant selection, we used the calibrated predictive distribution N (*μ*, (*s*^∗^*σ_e_*)^2^) on single mutations. When the goal is to avoid altering stability, we ranked variants predicted to be neutral (|*μ*| < 0.5 kcal mol^−1^) either by smallest |*μ*| or by the probability *P*_neutral_ that |ΔΔ*G*| < 0.5 kcal mol^−1^. Using *σ_e_* lowered the fraction of experimentally non-neutral variants among the top 20% from 19.2% to 11.0% on MegaScale-S and from 45.2% to 32.2% on FireProt-HF (Fig. 4A). Similarly, when choosing five predicted stabilizing candidates per protein, ranking by *P*(ΔΔ*G* < 0) rather than by *μ* alone reduced the fraction of experimentally destabilizing picks (ΔΔ*G*_exp_ ≥ 0.5 kcal mol^−1^) from 20.7% to 9.3% on MegaScale-S and from 41.4% to 35.7% on FireProt-HF (Fig. 4B; consistent across cutoffs, Extended Data Fig. 4C–F). It did not, however, increase the fraction of strongly stabilizing variants (ΔΔ*G*_exp_ ≤ −0.5 kcal mol^−1^), and neither gain transferred to double mutants. The uncertainty therefore helps avoid poor choices rather than find strongly stabilizing mutations.

At the protein level, accuracy differed substantially across systems; on MegaScale-D, for example, 9/20 proteins had *r* > 0.70 (mean 0.78) while 8/20 were below 0.50 (mean 0.35). Across proteins with at least 15 measured variants, higher mean *σ_e_* flagged poorly ranked proteins in FireProt-HF (*r* = −0.68, *p* < 0.001, 28 proteins; significant at any threshold ≥ 10, Table S4; Fig. 4C), where around a third of proteins reached *σ_e_* > 0.6 kcal mol^−1^. In MegaScale-S, where proteins had a narrower range of *σ_e_* and uniformly good accuracy, the correlation was weaker (*r* = −0.36, *p* = 0.057; Extended Data Fig. 5A). For double mutants, mean *σ_e_* was 20% lower than for single mutants despite a 42% higher MAE, indicating overconfidence in its predictions for doubles. Nevertheless, mean *σ_e_* still flagged poorly ranked proteins in MegaScale-D (*r* = −0.58, *p* = 0.007, 20 proteins; mean *r* of 0.71 vs. 0.46 for the six lowest- and highest-*σ_e_* proteins; Fig. 4D; PTMUL-D had only eight proteins with *N* ≥ 15, Table S4). Pooled over all five benchmarks on within-dataset ranks (95 proteins; Methods), mean *σ_e_* and per-protein *r* were negatively correlated (*ρ* = −0.41, permutation *p* = 2 × 10^−4^).

Within individual proteins, averaging raw *σ_e_* and MAE per position across the 28 MegaScale-S test domains gave a positive correlation in every protein (28/28, median *ρ* = 0.61, mean 0.54, range 0.01–0.79; Fig. 4E; MegaScale-D and the sparser literature sets lacked multi-variant site coverage for spatial mapping). On the strongest case, 2K5H (*r* = 0.79, *ρ* = 0.79), high *σ_e_* and high MAE map onto the same buried *β*-sheet strands while the exposed helix remains low in both (Fig. 4E; sequence trace in Extended Data Fig. 5C). Together, these results suggest that *σ_e_* improves single-mutant triage, flags poorly ranked proteins (including doubles), and pinpoints error-prone structural regions.

### 2.5 Biophysical rules driving stability and uncertainty

Because every node descriptor is an explicit physical or chemical quantity, integrated gradients (IG) (*26*) let us map each prediction back to residues and features in direct physical terms, rather than latent embeddings. Since the evidential head separates *μ* from *σ_e_*, we can apply the same method to log *σ_e_* to see what drives model confidence (Section 4.7). These attributions describe the model’s internal decision rules and learned biases, not direct causal biophysics. Averaged over many variants, feature importances agreed closely across the eight seeds (rank correlation 0.99 for both *μ* and log *σ_e_*). For individual variants, attributions of *μ* stayed moderately consistent (median 0.69), whereas those of log *σ_e_* did not (median 0.24), so for quantitative conclusions we interpret log *σ_e_* attributions as averages across groups of variants.

To see which features separate predicted destabilizing (*μ* > 1 kcal mol^−1^) from predicted stabilizing (*μ* < 0) single mutations, we computed each feature’s driving shift (Δ, the difference in mean signed attribution in kcal mol^−1^; Methods). Overall, loss of *hydrophobicity* (Δ = +0.47 kcal mol^−1^) was the strongest driver, followed by *volume* (+0.39), *VdW clashes* (+0.34), and *polar solvation* (+0.20). The model’s use of the structural environment was strongly local, dropping 7.9-fold per residue from the mutated site (22.5%) to residues > 9 Å away (2.9%; Extended Data Fig. 6B), with the wild-type solvent accessibility of the mutated site as the top environmental feature.

Attribution profiles depended strongly on burial (Fig. 5A; Table S7). In the buried core (RSA < 0.2), losing *hydrophobicity* carried a large destabilizing penalty (Δ_core_ = +0.70 kcal mol^−1^) that vanished at the surface (Δ_surf_ = −0.02). The *polar solvation* penalty fell fivefold from core to surface (+0.31 to +0.06 kcal mol^−1^) and was largest when a charge was introduced at a non-polar core site (+0.59 vs. −0.02 at the surface). In contrast, *volume* drove destabilization at all depths (Δ_core_ = +0.43, Δ_surf_ = +0.69 kcal mol^−1^) in a non-monotonic way, penalizing both cavity creation (Δ*V* ≪ 0) and steric overpacking (Δ*V* ≫ 0), with larger penalties for cavities. *Electrostatics* contributed almost only when the mutation changed charge (93% of the electrostatic attribution). Each substitution class was also handled through its own set of features (Fig. 5D): mutations to proline through *cyclic* and *backbone entropy*, mutations to glycine through *volume*, and hydrophobic-to-polar substitutions through *hydrophobicity*. The model has thus learned burial-dependent rules consistent with the hydrophobic effect (*39*), the cost of creating cavities (*40*), and the cost of burying charges (*41, 42*).

**Figure 5:**
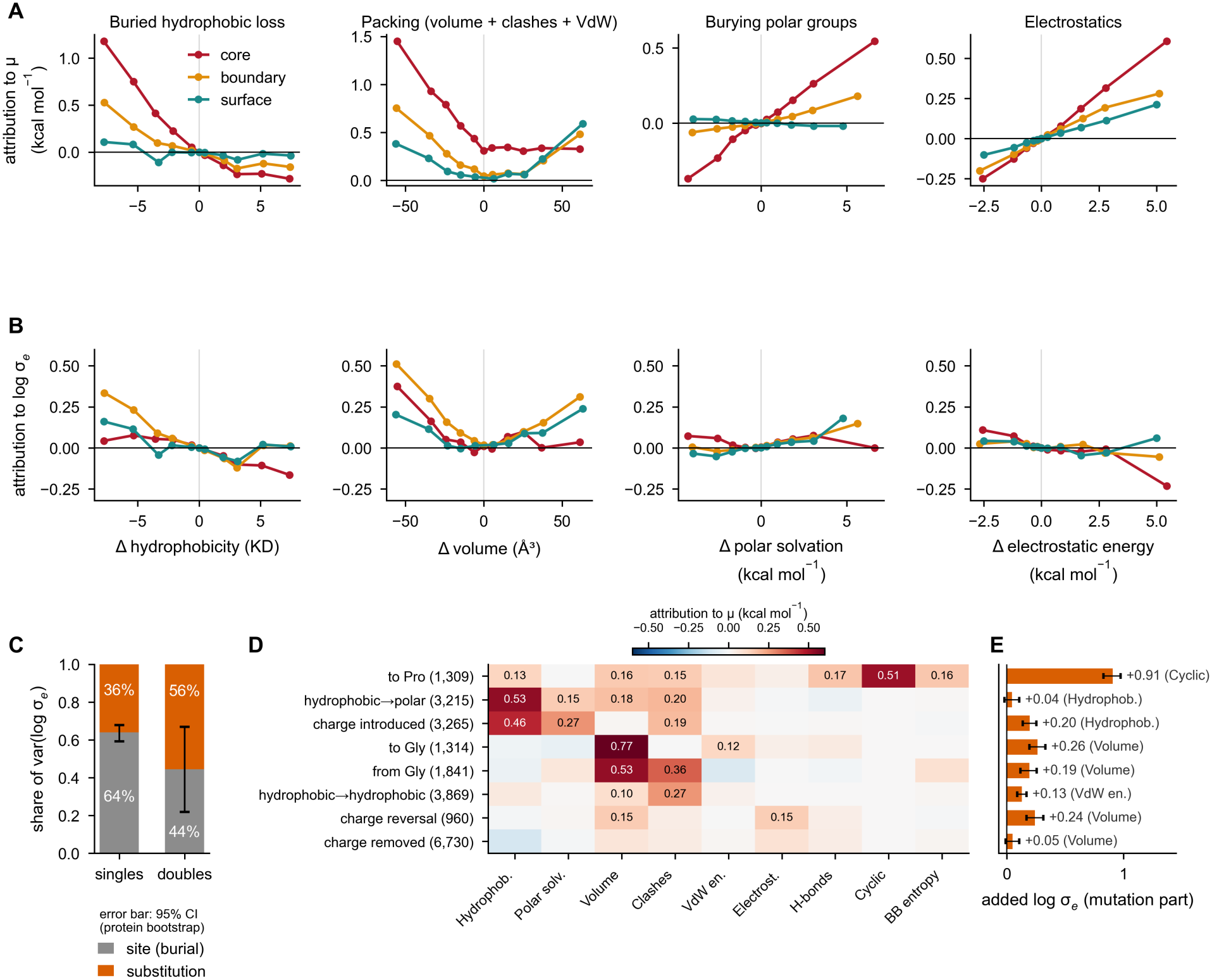
Burial-dependent stability rules and decoupled attribution of confidence. Integrated-gradient attributions on MegaScale-S (forward mutations, eight-model ensemble means), split by burial (core, RSA < 0.2; boundary, 0.2–0.5; surface, ≥ 0.5). (**A**) Mean attribution to predicted ΔΔ*G* (*μ*) versus feature change for hydrophobicity, packing (volume, clashes, and VdW energy against Δvolume), polar solvation, and electrostatics (six features carrying 64% of total attribution). (**B**) Attribution to log *σ_e_* across the same four rules. (**C**) Share of var(log *σ_e_*) explained by the site baseline (*g*_0_, burial) versus the substitution shift (*g* − *g*_0_) for single and double mutants (error bars, 95% protein-bootstrap CIs). (**D**) Mean attribution to *μ* per feature across substitution classes (variant counts in parentheses). (**E**) Mean uncertainty added by the substitution (*g* − *g*_0_, with 95% protein-bootstrap CIs; top contributing feature in parentheses).

Mutations predicted to be stabilizing were not simply the inverse of destabilizing ones. No feature contributed more than −0.08 kcal mol^−1^ toward stabilization (compared with +0.40 toward destabilization), and *VdW clashes* still carried a small penalty (+0.02 vs. +0.36). The model therefore has no strong dedicated stabilizing signal, but predicts stabilization mainly through the absence of penalties. This matches the selection results in Fig. 4B, where ranking by *P*(ΔΔ*G* < 0) removes destabilizing false positives without enriching strongly stabilizing hits. In double mutants (MegaScale-D), the driving hierarchy shifted toward steric packing: *volume* became the dominant separator (Δ = +0.94 kcal mol^−1^, 2.4 times the single-mutant value) and the largest source of attribution variance (42%, 95% CI 23–58%, compared with 18% for singles; Extended Data Fig. 6A). *Hydrophobicity*, by contrast, exhibited a near-zero mean attribution in predicted destabilizing doubles (0.00 vs. +0.40 in singles), while *VdW clashes* penalized stabilizing and destabilizing doubles similarly (+0.40 vs. +0.47 kcal mol^−1^).

Applying IG to log *σ_e_* splits each variant’s log-uncertainty into a site baseline (*g*_0_, the uncertainty assigned to a null mutation at that site) and a mutation-specific part (*g* − *g*_0_; Eq. 9). For single mutants, the site baseline carried 64% (95% CI 59–68%) of the variance in log *σ_e_* (compared with 44%, 22–67%, in doubles; Fig. 5C). It was set mainly by burial (mean raw *σ_e_* of 0.57, 0.39, and 0.27 kcal mol^−1^ in the core, boundary, and surface), and it is also this part that links *σ_e_* to prediction magnitude (*ρ* = 0.60 with |*μ*|, vs. −0.04 for the mutation-specific part). Likewise, per-position *g*_0_ alone recovers most of the 3D positional MAE tracking in Fig. 4E before specifying any mutant residue (median *ρ* = 0.51, 26/28 > 0, vs. 0.00 for *g* − *g*_0_ alone, though full *σ_e_* improves further to 0.61; Extended Data Fig. 5B). The mutation-specific part left core uncertainty unchanged on average (−0.06 in log *σ_e_*; 95% CI −0.12 to 0.00), but raised it at the boundary (+0.30; 0.24–0.36) and surface (+0.18; 0.13–0.22; Fig. 5B). The model therefore added uncertainty where its burial-dependent rules were least decisive, while uncertainty in the core came from the site itself. Clear structural penalties had the opposite effect: within each substitution class, the more *VdW clashes*, *electrostatics*, or *hydrogen bonds* raised *μ*, the more they lowered log *σ_e_* (*ρ* = −0.21, −0.16, and −0.12). Mutations to proline stood out as the most uncertain class (*σ_e_* = 0.76 kcal mol^−1^ vs. 0.50 for the next class), raising *σ_e_* about 2.5-fold above the site baseline (+0.91 in log *σ_e_*), mostly through *cyclic* (+0.37; Fig. 5E). Although these attributions do not improve error detection beyond *σ_e_* itself (ΔAUC < 0.01; Methods), decoupling *μ* and log *σ_e_* reveals how learned biophysical rules govern both model decision making and model confidence.

## 3 Discussion

GUESSER predicts ΔΔ*G* for single and double mutations within one local graph architecture while providing epistemic uncertainty (*σ_e_*) and feature-level attributions for both outputs. For single mutations, *σ_e_* ranks errors across all four benchmarks, improves ranking within kept subsets under within-bin filtering and cuts false positives when selecting neutral or stabilizing candidates on MegaScale-S and FireProt-HF, and, on MegaScale-S, matches absolute error magnitudes and maps error-prone positions onto 3D structure; at the protein level, mean *σ_e_* flags poorly ranked targets across pooled single- and double-mutant benchmarks. Attributing *μ* and log *σ_e_* to explicit descriptors shows that the network learns burial-dependent penalties consistent with the hydrophobic effect, cavity formation, and charge desolvation, while raising uncertainty where these rules are less decisive, such as at the boundary or for mutations to proline, and lowering it when a clear steric or electrostatic penalty dominates.

Replacing pretrained sequence or inverse-folding embeddings with 23 explicit physicochemical and energetic descriptors comes at a modest cost in single-mutant accuracy (*r* lower by 0.04–0.08 than ThermoMPNN on MegaScale-S, FireProt-HF, and SSYM, and by 0.13 on S669), while matching ThermoMPNN-D on MegaScale-D within a single jointly trained model. Pretrained representations capture broad structural and evolutionary priors from the PDB and large sequence databases, but they can also entangle folding stability with evolutionary or functional conservation and obscure which physical interactions drive a prediction. Explicit descriptors keep both the prediction and its confidence directly auditable. For example, attributions of *μ* show that on an unrelaxed wild-type backbone GUESSER predicts stabilization mainly through the absence of destabilizing penalties rather than favorable repacking, explaining why *σ_e_*-guided selection filters out destabilizing picks without enriching strongly stabilizing variants. Likewise, attributions of log *σ_e_* show that single-mutant uncertainty is set largely by the burial-driven site baseline (*g*_0_), which explains both why *σ_e_* correlates with |*μ*| (requiring within-bin filtering) and why positions with high prediction error (MAE) can be flagged largely from the wild-type structure alone before specifying a substitution, with the mutation-specific shift (*g* − *g*_0_) adding further refinement (Extended Data Fig. 5B).

The same analyses also clarify three limitations of the current model. First, GUESSER is overconfident on double mutations, with mean *σ_e_* 20% lower than on singles despite a 42% higher MAE. Within individual proteins, neither *σ_e_* nor the eight-seed ensemble spread ranks double-mutant errors reliably, paralleling the shift in log *σ_e_* variance away from the burial-set site baseline (*g*_0_, 64% in singles vs. 44% in doubles) toward substitution identity (56%; Fig. 5C) and limiting variant-level triage even though within-bin correlation filtering and protein-level flagging on MegaScale-D remain effective. Second, the model does not preserve antisymmetry on experimental reverse structures: on SSYM-Rev, correlation drops from *r* = 0.66 to 0.22 with a mean forward-plus-reverse bias of +0.84 kcal mol^−1^ that disappears when MadraX terms are removed (−0.04 kcal mol^−1^, at the cost of lower forward accuracy; Table S5). During training, reverse examples are built by swapping wild-type and *in silico* mutant graphs on the same unrelaxed wild-type backbone, where reversion removes steric clashes; on SSYM-Rev, starting from relaxed mutant crystal structures instead introduces new *in silico* clashes upon reversion to wild type, biasing MadraX energies toward destabilization in both directions. Third, training and calibrating on a single cDNA proteolysis assay of small domains, where low total folding stability and the assay’s [−1, 5] kcal mol^−1^ dynamic range introduce saturation at high destabilization, may limit transfer to heterogeneous literature benchmarks (such as S669) and, without thermodynamic-cycle augmentation, to stabilizing-enriched double mutants (PTMUL-D); similarly, the MegaScale-fitted scale factor *s*^∗^ underestimates absolute error magnitudes on higher-RMSE literature sets even though relative *σ_e_* ranking and selection probabilities remain effective.

Addressing these limitations points to clear next steps, including fast local side-chain or backbone relaxation and softer clash potentials to restore antisymmetry and capture stabilizing repacking, broader multi-assay training with thermodynamic-cycle augmentation, and order-specific uncertainty calibration alongside richer multi-mutant training data and representations so variant-level confidence transfers to higher-order mutants. The same combination of local energetic graphs, calibrated uncertainty, and decoupled attribution should transfer naturally to related problems such as protein–protein and protein–ligand binding.

## 4 Methods

### 4.1 Dataset preparation

To train the model, we used the cDNA display proteolysis data from (*31*), known as the MegaScale dataset, consisting of 356,226 single and double mutations. The same training, validation and test splits as ThermoMPNN-D (*4*) were used, which are based on clusters of sequence homology to not inflate test performance. This resulted in 210 proteins for training after excluding 29 proteins homologous to PTMUL-D (186,617 single and 85,253 double mutations), 31 for validation (27,328 and 10,282) and 28 for testing (28,172 single mutations with 18,574 double mutations in 20 of the 28 testing proteins). To benchmark the model, we used the sets described in Table 1. These sets were checked against the training and validation data using MMseqs2 with a 25% identity threshold. Only S669 contained homologs (52/669 variants), and excluding them changed the correlation by less than 0.01. For MegaScale, we used the AF2 (*43*) structures provided, and for the remaining benchmarks we used the experimental structures.

### 4.2 Protein graph representation

Proteins are represented as residue-level graphs *G* = (*V*, *E*) constructed from the local structural neighborhood of each mutated site. For each mutation, the subgraph retains all residues with at least one heavy atom within a 9 Å radius (18 Å diameter) of the mutated residue’s C*α* atom; because selection uses any heavy atom, a neighbor’s C*α* can lie beyond 9 Å (Extended Data Fig. 6B). Undirected edges (no self-loops, identical features in both directions) connect residue pairs with C*α*–C*α* distance *d_ij_* ≤ 9 Å. For double mutations, overlapping 9 Å neighborhoods merge into a single connected graph, whereas distant sites form two disconnected components within one graph (Fig. 1B).

Each node carries 23 explicit features (Table S2): 11 amino-acid descriptors, wild-type solvent-accessible surface area (SASA), and 11 per-residue energy terms computed with MadraX (*29*). Mutant 3D coordinates are generated directly from the input PDB using MadraX’s mutation engine (madrax.mutate.mutatingEngine.mutate) and scored with MadraX’s ForceField without prior structure repair, rotamer search, neighbor repacking, or energy minimization: the wild-type backbone (N, C*α*, C, O, OXT) is kept fixed, wild-type side-chain atoms (C*β*, C*γ*, C*δ*, C*ε*) sharing an atom name with the mutant residue are retained, and remaining heavy atoms are placed from a single fixed internal geometry per residue type. Wild-type and mutant graphs share the same topology and differ only in their node descriptors.

Each edge carries two geometric features: [cos(**v***_i_*, **v** *_j_*), *d_i j_*], where **v***_i_* is the C*α* → C*β* orientation vector (for glycine, a pseudo-C*β* placed 1.5 Å along the backbone-plane normal) and *d_i j_* is the C*α*–C*α* Euclidean distance in Å.

### 4.3 Graph neural network architecture

Because the wild-type and mutant graphs share the same topology, GUESSER concatenates the wild-type node features and mutation-induced differences, [**x**_WT_, **x**_MT_ − **x**_WT_] (46 features per node), and encodes them with four GATv2 message-passing layers (*44*) using residual connections (Fig. 1A; hyperparameters in Table S1). Inside each message-passing layer, the edge distance *d_i j_* is expanded onto 32 Gaussian radial basis functions alongside the side-chain orientation cosine.

The predicted stability shift *γ* is formed as the sum of three additive terms, *γ* = *γ*_base_ + *γ*_epi_ + *γ*_phys_: a global graph readout (*γ*_base_), a linear physics prior (*γ*_phys_) on the summed MadraX energy differences, and an attention-based multi-mutation branch (*γ*_epi_) that models non-additive interactions and is forced to zero for single mutations. The learned graph representation and additive mean feed into the evidential regression head to predict ΔΔ*G* and its predictive uncertainty in a single forward pass.

### 4.4 Evidential regression

Rather than predicting a point estimate of the mutation-induced ΔΔ*G*, GUESSER uses Deep Evidential Regression (DER) (*20*) to jointly estimate both the predicted ΔΔ*G* and the associated predictive uncertainty. The evidential regression head predicts the four parameters *γ*, *ν*, *α*, *β* of a Normal-Inverse-Gamma (NIG) distribution, where *γ* is the predicted ΔΔ*G* and the remaining parameters quantify the evidence supporting that prediction (Fig. 1A). Positivity constraints are enforced as *ν* = softplus(·) + 10^−6^, *α* = softplus(·) + 1 + 10^−6^ (unbounded above), and *β* = softplus(·) + 10^−6^.

The NIG formulation decomposes predictive uncertainty into aleatoric and epistemic components. Aleatoric uncertainty reflects intrinsic uncertainty present in the data, whereas epistemic uncertainty captures uncertainty from limited model knowledge. The predicted stability change together with the corresponding uncertainty estimates are obtained directly from the evidential parameters as

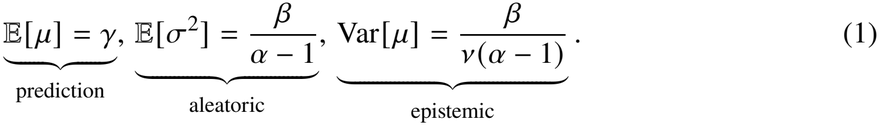

Throughout this work, the predicted ΔΔ*G* is the expected mean *γ* averaged over the eight ensemble members *s* (independently trained GNN models), which we denote 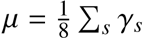. For the ensemble, the epistemic uncertainty was obtained by averaging the variance over the ensemble members, as 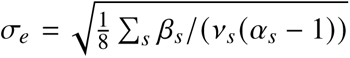, and the aleatoric uncertainty as 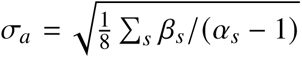. Additionally, we used the inverse total evidence, 1/Φ = 1/(2*ν* + *α*) averaged in the same way as an evidence-based uncertainty score. In contrast to *σ_e_*, 1/Φ is unitless and therefore only used for ranking. Because raw *σ_e_* underestimated the observed error, we applied an empirical calibration fitted on the pooled MegaScale validation set (37,610 variants), yielding a single scale factor applied unchanged to all test sets:

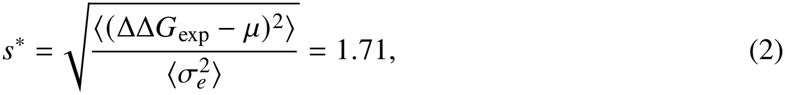

### 4.5 Training

Models were trained with the Deep Evidential Regression objective (*20*) combined with an antisymmetry constraint (*11, 33*). For each training variant, a reverse example (MT → WT, target −ΔΔ*G*_exp_) was constructed by swapping the wild-type and mutant graphs, and both directions were optimized jointly:

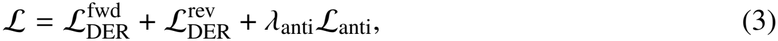

where L_DER_(*y*; *γ*, *ν*, *α*, *β*) = *L*_NLL_ + *λ* |*y* − *γ*|(2*ν* + *α*) is the Amini et al. (*20*) NIG negative log-likelihood plus evidence regularizer (with *λ* ramped linearly from 0 to 0.05 over the first 30 epochs), and *L*_anti_ = ⟨(*γ*_fwd_ + *γ*_rev_)^2^⟩ penalizes deviations from ΔΔ*G*_fwd_ = −ΔΔ*G*_rev_ in unstandardized kcal mol^−1^ with *λ*_anti_ = 1.0.

Parameters were optimized with AdamW (*45*) and early stopping on validation Pearson *r* (all hyperparameters in Table S1). Eight models were trained independently with different random seeds (42–49), after which the calibration factor *s*^∗^ (Eq. 2) was fitted on the validation set and held fixed across all test benchmarks.

### 4.6 Statistics

Model accuracy was assessed with Pearson (*r*) and Spearman (*ρ*) correlation coefficients and root-mean-square error (RMSE, kcal mol^−1^). Because variants from the same protein are not independent, 95% confidence intervals are percentile intervals from a protein-level bootstrap, in which proteins are resampled with replacement (1,000 resamples unless stated otherwise; Section 4.7 gives the counts for the attribution analyses). For the non-additivity of double mutants (Fig. 2C), site pairs were resampled instead of proteins. To test for pair-specific coupling beyond global saturation, partial Spearman correlations between *E*_calc_ and *E*_exp_ controlling for ΔΔ*G_A_*_,exp_ + ΔΔ*G_B_*_,exp_ were computed as Pearson correlations of ordinary least-squares residuals on rank-transformed variables.

For the pooled analysis over MegaScale-S, MegaScale-D, FireProt-HF, S669 and PTMUL-D datasets, both the mean *σ*_e_ and the *r* for each protein were converted to percentile ranks within each dataset. Significance was assessed with a one-sided permutation test in which the *σ*_e_ ranks were permuted within each dataset (5,000 permutations, giving a smallest attainable *p* of 2 × 10^−4^). For positional mapping, *σ*_e_ and the absolute error were averaged per position within each protein, and their Spearman correlation was computed across positions.

Burial is given by the relative solvent accessibility (RSA) of the mutated residue: its SASA in the wild-type structure, computed with the Shrake–Rupley algorithm (*46*) as implemented in Biopython (*47*), divided by the theoretical maximum of Tien et al. (*48*). Sites were classified as core (RSA < 0.2), boundary (0.2 ≤ RSA < 0.5) or surface (RSA ≥ 0.5). For double mutants, the mean RSA of the two sites was used.

For the error rejection curves, predictions were removed in order of decreasing uncertainty and the MAE of the retained set was computed at the retained fractions (from 1 to 0.05). AUCO is the area between this curve and the curve given by an oracle, in which the predictions are removed in order of their true absolute error, divided by the same area with random removal so that 0 corresponds to perfect removal and 1 to random (*17*). For calibration, the predictions were split into *K* = 10 bins of equal size by *σ*, and the expected normalized calibration error (ENCE) was computed as (*38*)

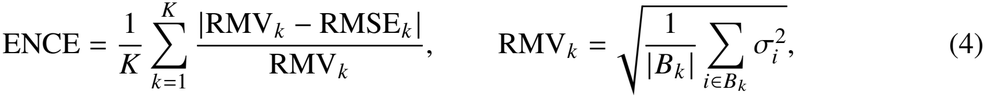

where the root mean variance RMV*_k_* and RMSE*_k_* are computed over the predictions *B_k_* in bin *k*.

For selective prediction within bins, predictions were grouped by predicted ΔΔ*G* (≤ −0.5, −0.5 to 0.5, 0.5 to 1.5, 1.5 to 3 and > 3 kcal mol^−1^ for single and double mutants), and the same fraction of the most uncertain predictions was removed from every bin. As a check that the result does not depend on the bin edges, *σ_e_* was also normalized by its typical value at the same predicted ΔΔ*G* (log-ratio to the mean among the 200 validation predictions closest in *μ*), which gave the same MAE reduction as binning.

For variant selection, calibrated predictive distributions N (*μ*, (*s*^∗^*σ_e_*)^2^) were used to rank predicted-neutral single mutants (|*μ*| < 0.5 kcal mol^−1^) by *P*_neutral_ = Φ_N_ ((0.5 − *μ*)/(*s*^∗^*σ_e_*)) − Φ_N_ ((−0.5 − *μ*)/(*s*^∗^*σ_e_*)) and predicted-stabilizing candidates by *P*(ΔΔ*G* < 0) = Φ_N_ (−*μ*/(*s*^∗^*σ_e_*)), where Φ_N_ is the standard normal cumulative distribution function.

### 4.7 Explainability through integrated gradients

To understand what drives the predictions of the model, we used integrated gradients (IG) (*26*). Simply put, IG moves in a straight line from a baseline input to the real input and sums, along the way, how much each input feature changes the output. For a function *F* that maps an input **x** to a scalar output, and a baseline **x**^′^, IG integrates the gradient along the straight path from the baseline to the input,

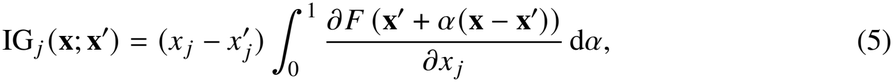

where the attributions sum to *F*(**x**) −*F*(**x**^′^) (completeness). The attributions thus explain the change in output from the baseline to the input, and the baseline decides which change is explained. We use two baselines, described below.

#### Inputs and attributed outputs

We write the wild-type node features as **X**_wt_ and the mutation-induced changes as Δ**X** = **X**_mt_ − **X**_wt_. The graph topology and edge features are identical in both states and were kept fixed, so only the 23 node features (Table S2) are attributed. We attribute both the predicted ΔΔ*G* (*μ*) and the epistemic uncertainty (*σ_e_*), using

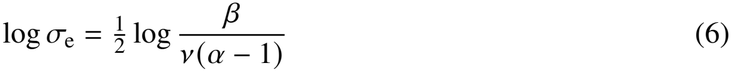

so that contributions act on a relative scale. Using the logarithm turns the product of the evidential parameters into a sum, which suits the additive attributions from IG, so that an attribution of +0.1 corresponds roughly to an increase in *σ_e_* of 10%. Attributions to the predicted ΔΔ*G* (*μ*) are in kcal mol^−1^, with positive values acting towards a destabilizing prediction. In the following equations, *F* is the network mapping (**X**_wt_, Δ**X**) to either *μ* or log *σ*_e_.

#### Mutation and environment attributions

As the model receives the wild-type features and mutation-induced changes as separate inputs, we can ask two different questions by varying one input and fixing the other. The *mutation attribution* varies Δ**X**, starting from a null mutation, and asks which of the changes introduced by the mutation drive the output. The *environment attribution* varies **X**_wt_, starting from the mean of the graph, and asks how the structural context modulates the effect of the mutation. In the *mutation attribution*, Δ**X** is integrated from zero (a null mutation) with the wild-type environment held fixed, giving

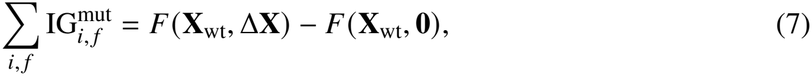

showing how each mutation-induced feature change shifts the output relative to the null mutation. Only residues whose features change can receive a mutation attribution, *i.e.* the mutated residue(s) and the neighbors whose MadraX terms change. Burial classes (core, boundary, surface) are defined by the relative solvent accessibility (RSA) of the mutated site (Section 4.6). The SASA is taken from the wild-type structure in both graphs and receives no mutation attribution. For *μ*, the baseline *μ*_null_ = *μ*(**X**_wt_, **0**) is the prediction for a mutation that changes nothing. Since antisymmetry is only enforced through the loss, *μ*_null_ is not exactly zero, but small (median |*μ*_null_| = 0.02 and 0.08 kcal mol^−1^ for single and double mutants), so the mutation attributions account for nearly all of the prediction.

In the *environment attribution*, **X**_wt_ is instead integrated from **X̄**_wt_, with Δ**X** held fixed, in which every node is assigned the per-feature mean over all nodes in the same graph (including the mutated residue(s)),

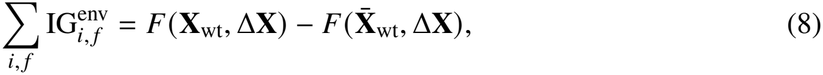

showing how the structural surroundings, including the burial of the mutated site itself, relative to the average residue in the same graph modulate the effect of the mutation.

#### Site baseline and mutation-specific uncertainty

Applied to the uncertainty, Eq. 7 splits the log-uncertainty *g* of each variant into two parts,

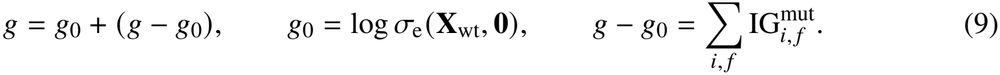

We refer to *g*_0_, the uncertainty the model assigns to a null mutation at the same site, as the *site baseline*, and to *g* −*g*_0_, the change in uncertainty caused by the substitution, as the *mutation-specific part*.

#### Feature and residue attributions

The per-node and per-feature attributions IG*_i_*, *_f_* are summed over nodes to obtain feature attributions, *A _f_* = ∑*_i_* IG*_i_*, *_f_*, or over features to obtain residue attributions, *R_i_* = ∑*_f_* IG*_i_*, *_f_*, that can be mapped back onto the structure. The importance of a feature is its mean |*A _f_* | over variants. All attributions were computed for each of the eight ensemble members and averaged. Since IG is linear in *F*, the averaged attributions of *μ* are exactly the attributions of the ensemble prediction. For the uncertainty, the averaged attributions explain the mean of the members’ log *σ*_e_ (*g* in Eq. 9). This is not identical to the logarithm of the ensemble *σ*_e_ (Section 4.4), which averages the variances, but the two are closely correlated (Spearman *ρ* = 0.995 and 0.990 for single and double mutants).

To describe how the environment attribution falls off with distance, we computed for each variant the share of the absolute environment attribution per residue in shells of C*α* distance to the nearest mutated residue (the mutated residue itself, 0–6, 6–9 and > 9 Å), and averaged the shares over variants.

#### Driving shifts and variance shares

To find which features separate predicted destabilizing from predicted stabilizing mutations, we define the *driving shift* of feature *f* as the difference in mean mutation attribution to *μ* between the two groups,

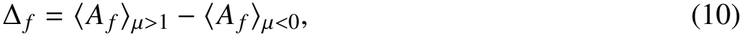

with *μ* in kcal mol^−1^. The groups are defined by the predicted ΔΔ*G*, since the attributions explain the prediction. For the burial-dependent shifts, Eq. 10 was evaluated separately within each burial class (Section 4.6).

To quantify how much a component *c* contributes to the variation of an attributed output *y* across variants, we use its *variance share*,

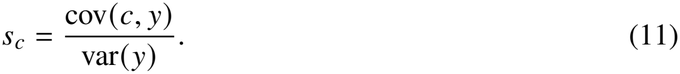

For the prediction, *y* = *μ* − *μ*_null_ and *c* = *A _f_* ; for the uncertainty, *y* = *g* and *c* is either *g*_0_ or *g* − *g*_0_. Because the components sum to *y* by completeness, their shares sum to one, although a single share can be negative.

#### Substitution classes

Substitutions were assigned to classes in the following order: to proline, from proline, to glycine and from glycine; then, by side-chain charge (Asp, Glu, Lys and Arg charged), charge reversal, charge introduced, charge removed and charge kept; and otherwise hydrophobic→polar, polar→hydrophobic, hydrophobic→hydrophobic and polar→polar, with A, V, I, L, M, F, W and C counted as hydrophobic and S, T, N, Q, Y and H as polar. The within-class correlation between a feature’s attributions to *μ* and to log *σ*_e_ is the Spearman correlation computed within each class with at least 100 variants in which the feature changes, averaged over classes.

#### Consistency across ensemble members

For each ensemble member, the features were ranked by importance, and the agreement between two members was taken as the Spearman correlation between their rankings, averaged over all 28 pairs of members. The per-variant agreement is the same mean pairwise correlation computed on the 23 signed feature attributions of a single variant, reported as the median over variants.

#### Error detection from the uncertainty attributions

To test whether the uncertainty attributions identify errors beyond *σ*_e_ itself, we took the quarter of single mutants with the highest *σ*_e_ within each protein and classified large (> 1 kcal mol^−1^) against small (< 0.5 kcal mol^−1^) absolute errors with *L*_2_-regularized logistic regression (*C* = 0.1, standardized inputs), evaluated by five-fold cross-validation grouped by protein. The baseline model used log *σ*_e_, *g*_0_, *g* − *g*_0_, *μ* and RSA. The full model added indicators for substitution class × burial class and the 46 mutation and environment attributions of log *σ*_e_.

#### Numerical integration and confidence intervals

The integral in Eq. 5 was evaluated with 64-point Gauss–Legendre quadrature in double precision. The completeness error was below 3 × 10^−3^ kcal mol^−1^ for 99% of variants (maximum 0.03 kcal mol^−1^ for *μ* and 0.01 for log *σ*_e_). Confidence intervals are 95% intervals from a protein-level bootstrap (Section 4.6), with 2,000 resamples for means and driving shifts and 300–500 for variance shares and correlations.

### 4.8 Use of large language models

Throughout this work, large language models (Claude and Gemini) were used to assist with code debugging, refactoring analysis and visualization scripts, and polishing author-written drafts. All model code, experiments, statistical analyses, and reported values were independently verified by the authors, who take full responsibility for the work.

## Author contributions

D.S. designed the study, wrote the code, performed the simulations, generated and analyzed the data, and wrote the initial draft. L.K. co-designed the study, co-supervised, and analyzed the data. J.Å. co-supervised, secured funding, and analyzed the data. H.G.T. conceived the research, secured funding, supervised the work, analyzed the data, and wrote the manuscript. All authors contributed to and approved the final version of the manuscript.

## Data availability

All benchmark datasets used in this study are publicly available from their original sources: MegaScale (*31*) and the homology-clustered ThermoMPNN/ThermoMPNN-D splits (*4, 12*), FireProtDB (*32*), SSYM (*33*), S669 (*34*), PTMUL (*10*), and ProteinGym (*35*). Processed benchmark splits and evaluation outputs are provided at https://github.com/davsjob/guesser.

## Code availability

Source code for GUESSER, model training, inference, and figure reproduction is available at https://github.com/davsjob/guesser.

## Extended Data

**Extended Data Fig. 1:**
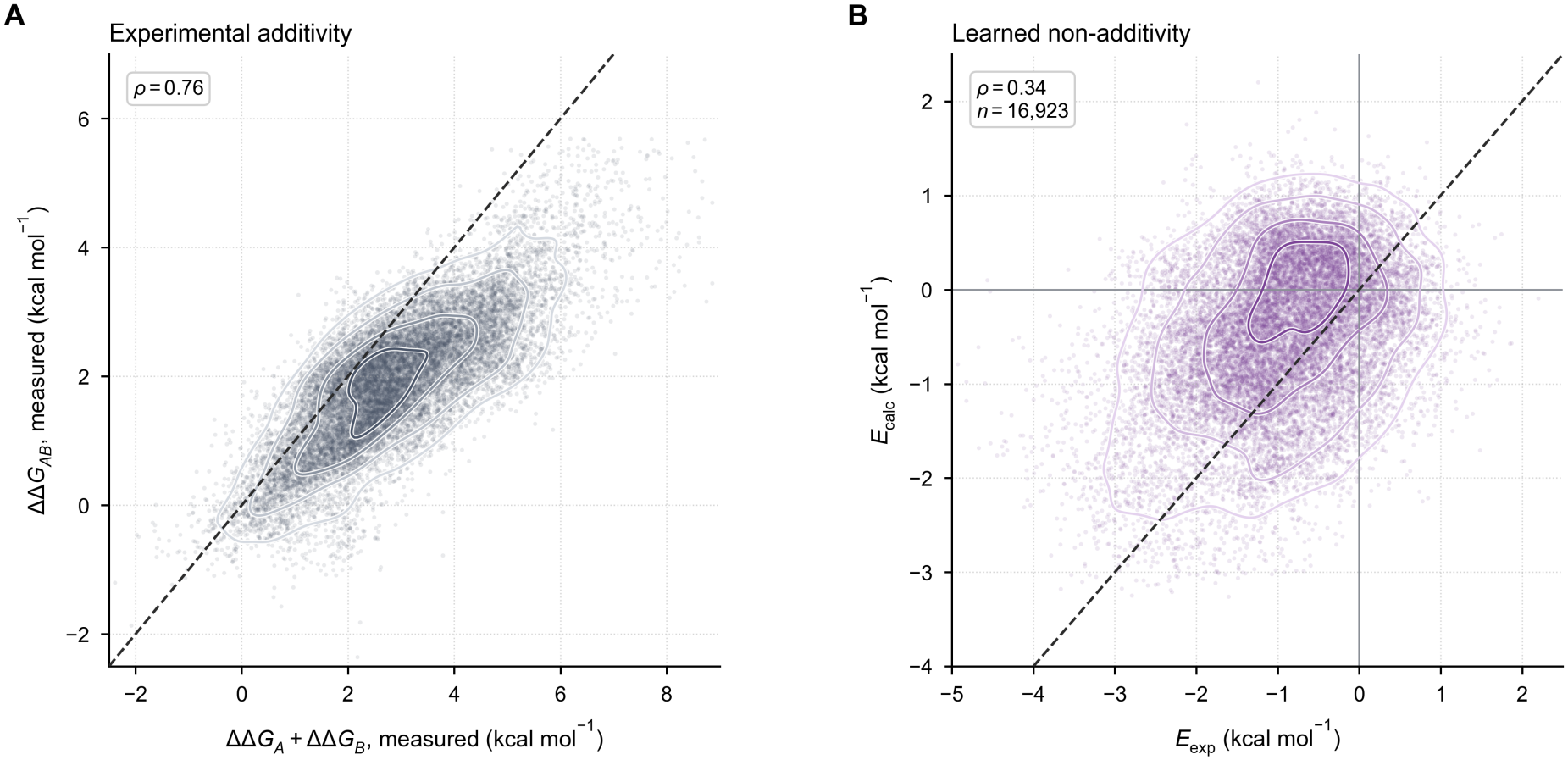
Experimental additivity and learned non-additivity of double mutants. MegaScale-D forward test variants with both constituent single mutations measured (*n* = 16,923; eight-model ensemble). (**A**) Measured double-mutant ΔΔ*G_AB_* versus the sum of measured single-mutant effects ΔΔ*G_A_* + ΔΔ*G_B_* (*ρ* = 0.76; contours, point density; dashed line, *y* = *x*). For 21% of pairs, ΔΔ*G_A_* + ΔΔ*G_B_* exceeds the assay’s [−1, 5] kcal mol^−1^ dynamic range; restricting to the 13,411 in-range pairs raises the regression slope from 0.56 to 0.65 and reduces mean *E*_exp_ from −0.96 to −0.70 kcal mol^−1^. (**B**) Predicted non-additivity (*E*_calc_ = *μ_AB_* − *μ_A_* − *μ_B_*) versus experimental non-additivity (*E*_exp_ = ΔΔ*G_AB_*_,exp_ − ΔΔ*G_A_*_,exp_ − ΔΔ*G_B_*_,exp_; *ρ* = 0.34; dashed line, *y* = *x*).

**Extended Data Fig. 2:**
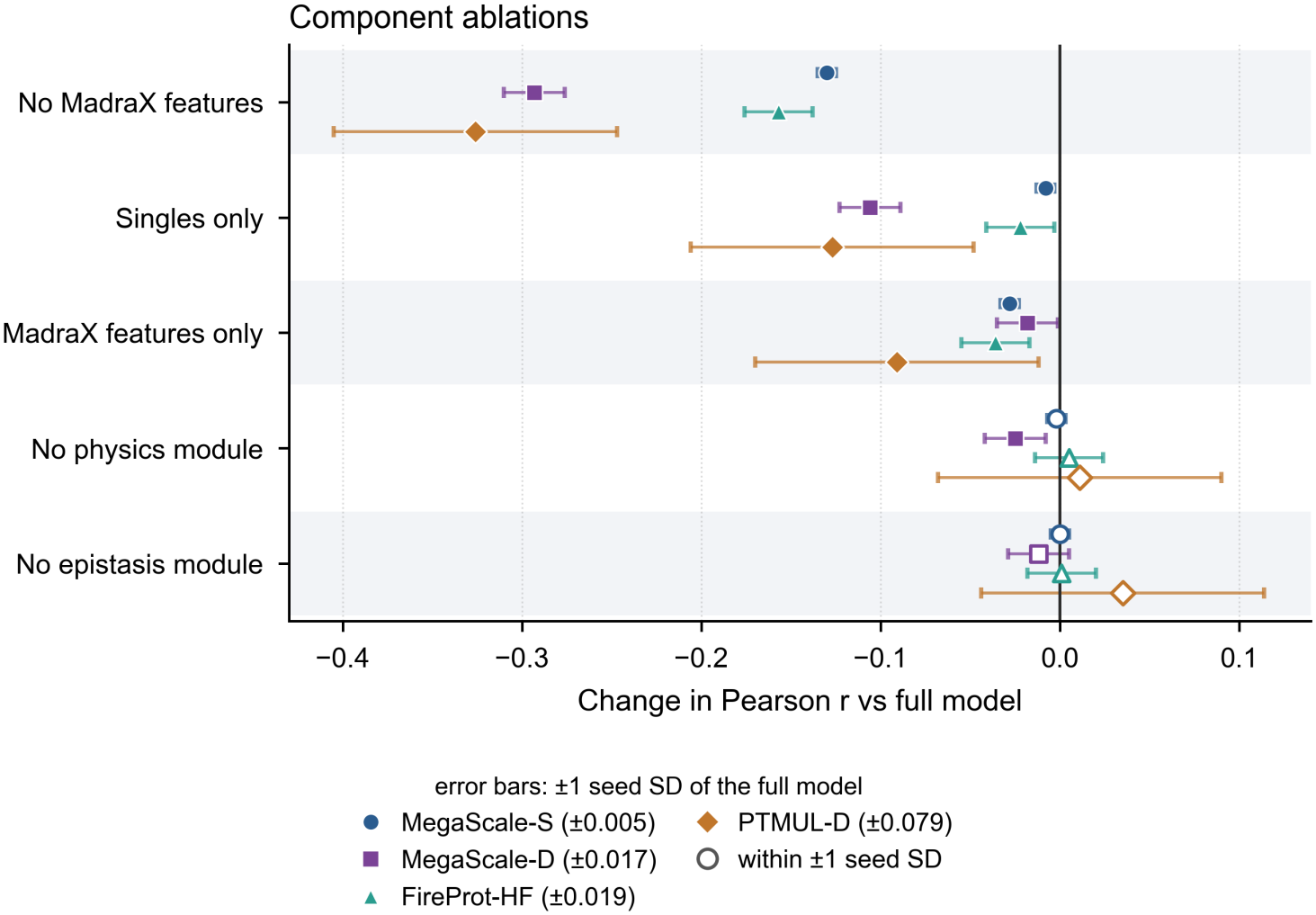
Component ablations across single- and double-mutant benchmarks. Change in Pearson *r* relative to the full model across MegaScale-S, MegaScale-D, FireProt-HF, and PTMUL-D (mean over four seeds, 42–45; full results in Table S5). Error bars show ±1 between-seed standard deviation of the full model on each dataset (±0.005, ±0.017, ±0.019, and ±0.079, respectively); open markers indicate changes smaller than one seed standard deviation.

**Extended Data Fig. 3:**
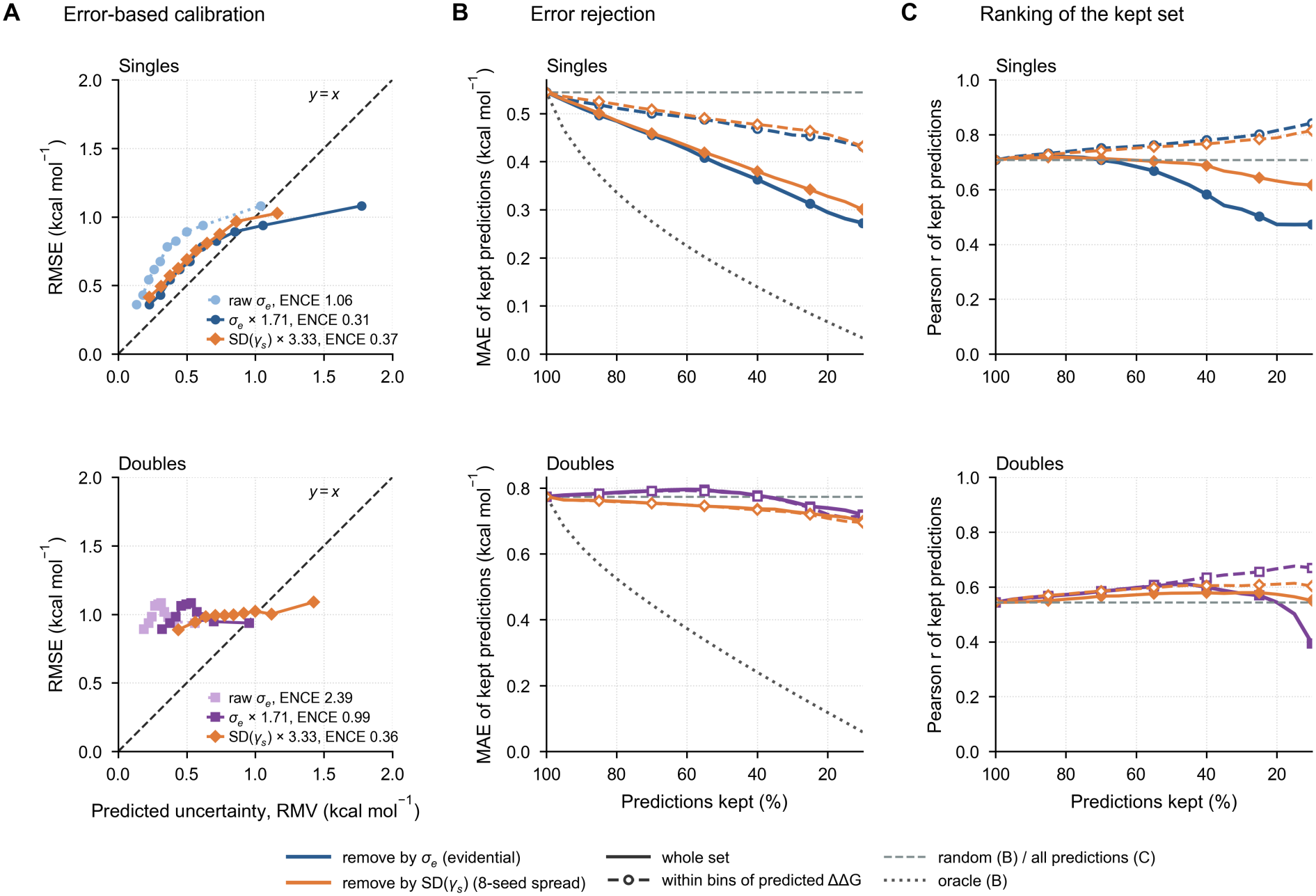
Evidential uncertainty versus inter-seed ensemble spread. Single (top row, *n* = 28,172) and double (bottom row, *n* = 18,574) forward mutations on the MegaScale test sets, comparing evidential *σ_e_* (blue/purple) against the eight-seed prediction standard deviation SD(*γ_s_*) (orange). (**A**) Error-based calibration across deciles of predicted uncertainty for raw *σ_e_*, calibrated *s*^∗^*σ_e_* (×1.71), and calibrated SD(*γ_s_*) (×3.33, fitted on MegaScale validation; dashed line, *y* = *x*). (**B**) MAE of kept predictions when filtering by *σ_e_* or SD(*γ_s_*) across the whole set (solid) or within bins of predicted ΔΔ*G* (dashed; grey dashed, random; grey dotted, oracle). (**C**) Pearson *r* of the kept predictions under whole-set versus within-bin filtering (grey dashed, full-set *r*).

**Extended Data Fig. 4:**
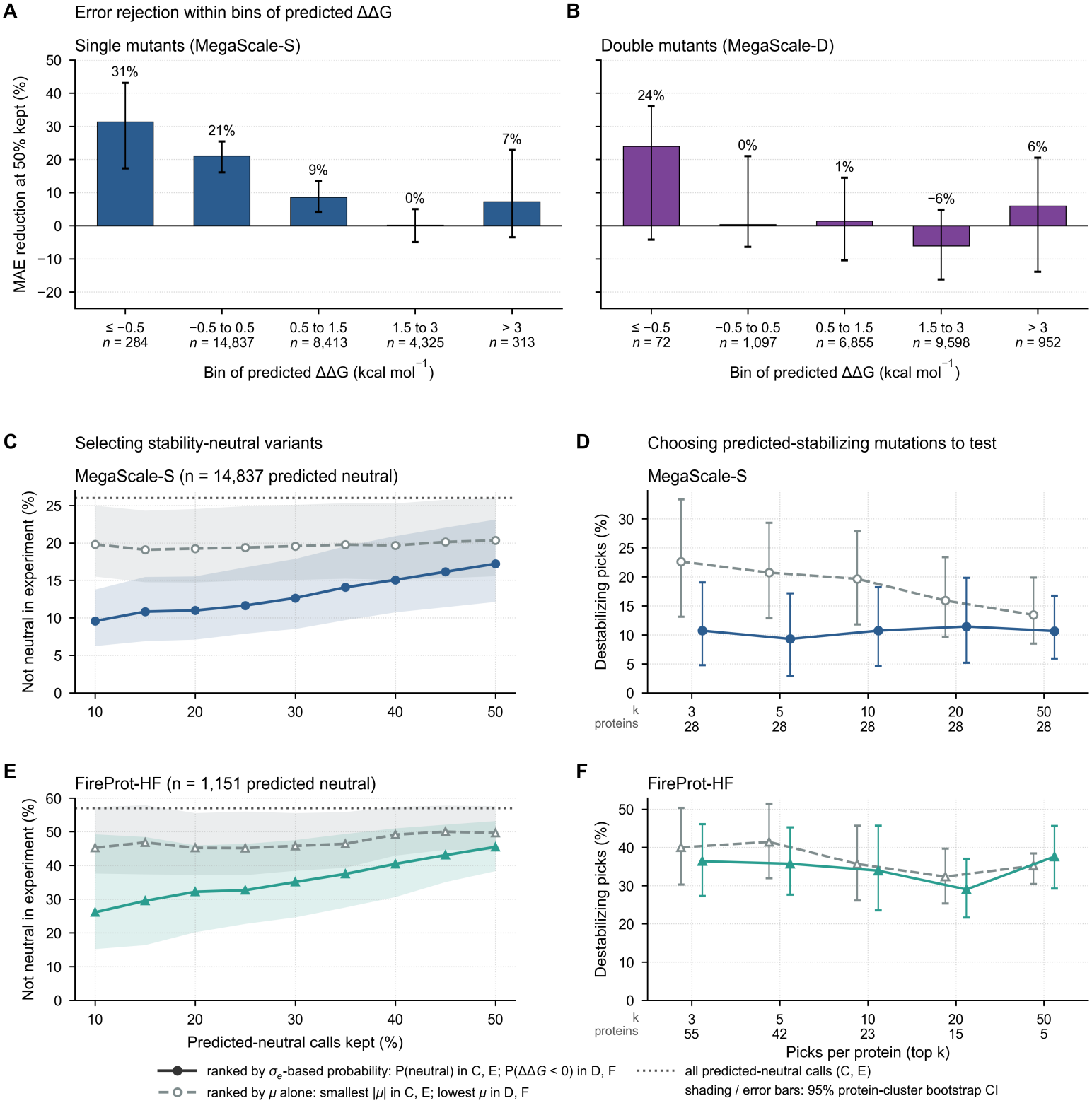
Within-bin error rejection and variant-selection threshold sweeps. Forward mutations, eight-model ensemble; error bars and shading show 95% protein-cluster bootstrap CIs (1,000 resamples). (**A**,**B**) Percentage MAE reduction within each bin of predicted ΔΔ*G* after removing the 50% highest-*σ_e_* predictions in that bin for (**A**) MegaScale-S and (**B**) MegaScale-D (variant counts shown beneath each bin). (**C**,**E**) Experimentally non-neutral fraction (|ΔΔ*G*_exp_| ≥ 0.5 kcal mol^−1^) among retained predicted-neutral single mutants (|*μ*| < 0.5 kcal mol^−1^) across retention thresholds from 10% to 50% on (**C**) MegaScale-S (*n* = 14,837) and (**E**) FireProt-HF (*n* = 1,151), ranked by |*μ*| (grey dashed) or calibrated *P*_neutral_ (solid; dotted line, all predicted-neutral calls). (**D**,**F**) Experimentally destabilizing fraction (ΔΔ*G*_exp_ ≥ 0.5 kcal mol^−1^) among the top *k* predicted-stabilizing candidates per protein (*k* = 3, 5, 10, 20, 50; protein counts beneath each *k*) on (**D**) MegaScale-S and (**F**) FireProt-HF, ranked by *μ* (grey dashed) or calibrated *P*(ΔΔ*G* < 0) (solid).

**Extended Data Fig. 5:**
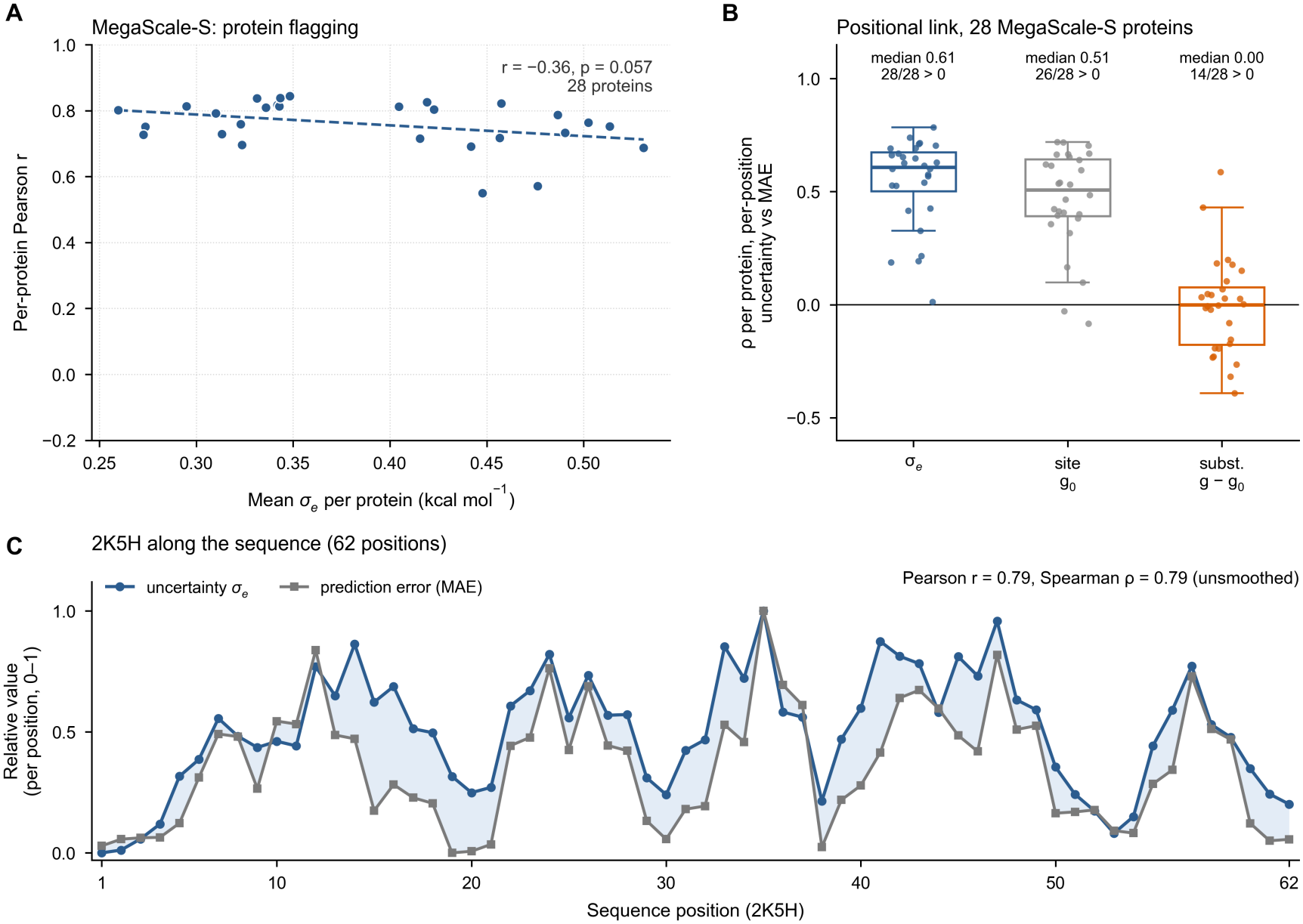
Protein- and position-level uncertainty diagnostics on MegaScale-S. Forward single mutations across the 28 MegaScale-S test proteins (eight-model ensemble). (**A**) Mean *σ_e_* versus per-protein Pearson *r* (*r* = −0.36, *p* = 0.057; dashed line, least-squares fit). (**B**) Per-protein Spearman *ρ* between per-position MAE and per-position uncertainty *σ_e_* (blue; median 0.61, 28/28 > 0), the site baseline *g*_0_ (grey; median 0.51, 26/28 > 0), or the mutation-specific shift *g* − *g*_0_ (orange; median 0.00, 14/28 > 0). (**C**) Per-position *σ_e_* (blue) and MAE (grey) along all 62 positions of 2K5H (three-residue rolling mean, min–max scaled 0–1; unsmoothed *r* = 0.79, *ρ* = 0.79).

**Extended Data Fig. 6:**
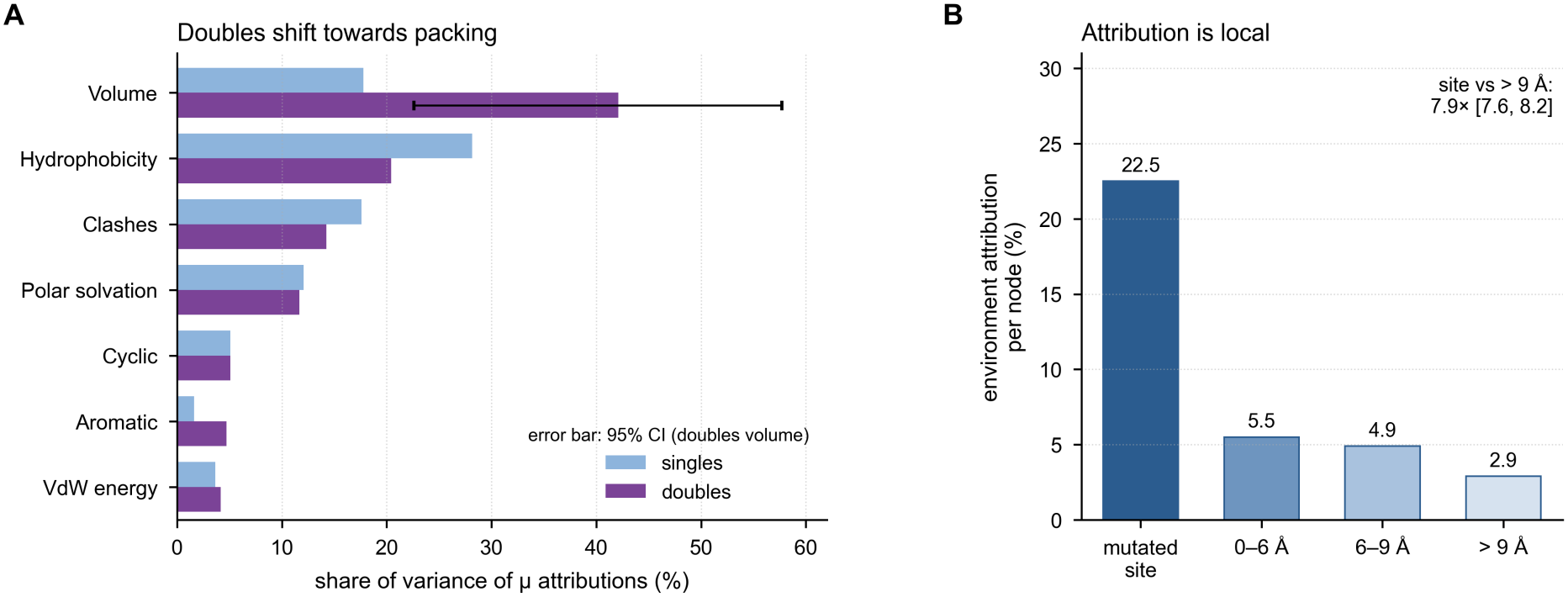
Packing dominance in double mutants and spatial locality of environment attributions. Integrated-gradient attributions on MegaScale test sets (forward mutations, eight-model ensemble). (**A**) Share of variance in mutation attributions to *μ* (cov(*A _f_*, *μ* − *μ*_null_)/var(*μ* − *μ*_null_); Eq. 11) for the seven top features in single (light blue; volume 17.8%, 95% CI [14.7, 21.2]) versus double (purple; volume 42.1%, error bar [22.6, 57.7]) mutations. (**B**) Mean share of absolute environment attribution per graph node across C*α*–C*α* distance shells from the mutated site on MegaScale-S (7.9-fold drop from the mutated site to > 9 Å, 95% CI [7.6, 8.2]).

## Supplementary Materials

**Table S1:**
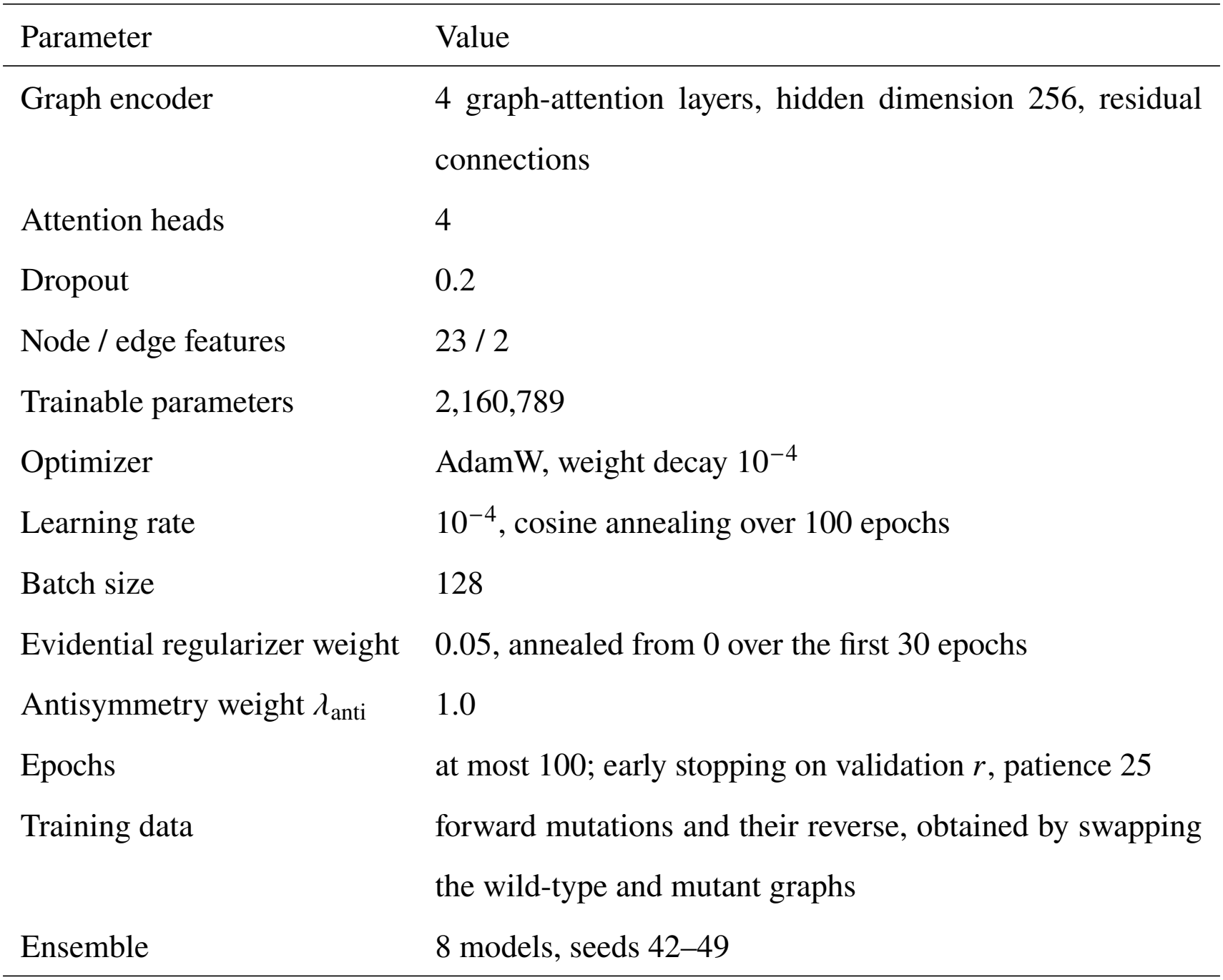
Training parameters. All eight ensemble members used the same settings and differed only in the random seed.

| Parameter | Value |
|---|---|
| Graph encoder | 4 graph-attention layers, hidden dimension 256, residual connections |
| Attention heads | 4 |
| Dropout | 0.2 |
| Node / edge features | 23 / 2 |
| Trainable parameters | 2,160,789 |
| Optimizer | AdamW, weight decay 10<sup>−4</sup> |
| Learning rate | 10<sup>−4</sup>, cosine annealing over 100 epochs |
| Batch size | 128 |
| Evidential regularizer weight | 0.05, annealed from 0 over the first 30 epochs |
| Antisymmetry weight *λ*<sub>anti</sub> | 1.0 |
| Epochs | at most 100; early stopping on validation *r*, patience 25 |
| Training data | forward mutations and their reverse, obtained by swapping the wild-type and mutant graphs |
| Ensemble | 8 models, seeds 42–49 |

**Table S2:** Node features. Amino-acid descriptors are fixed per residue type; SASA is computed on the wild-type structure and is identical in the wild-type and mutant graphs; MadraX terms are per-residue energies recomputed for the mutant structure. All features are used in their raw units.

| Feature | Group | Definition |
|---|---|---|
| Hydrophobicity | Amino acid | Kyte–Doolittle hydropathy (*49*) |
| Volume | Amino acid | Residue volume, Å<sup>3</sup> (Gly 36.3 to Trp 135.4) (*50*) |
| Charge | Amino acid | Side-chain charge: +1 (Lys, Arg), −1 (Asp, Glu), oth-erwise 0 |
| H-bond donors | Amino acid | Number of side-chain donor hydrogens (0–5) |
| H-bond acceptors | Amino acid | Number of side-chain acceptor lone pairs (0–4) |
| Entropy | Amino acid | Side-chain conformational entropy (0 for Ala, Gly, Pro) (*51*) |
| Polarizability | Amino acid | Side-chain polarizability (*52*) |
| Aromatic | Amino acid | 1 for His, Phe, Trp, Tyr |
| Sulfur | Amino acid | 1 for Cys, Met |
| Branched | Amino acid | 1 for *β*-branched Ile, Thr, Val |
| Cyclic | Amino acid | 1 for Pro |
| SASA | Burial | Solvent-accessible surface area in the wild-type struc-ture, Å<sup>2</sup> |
| Disulfide bonds | MadraX | Per-residue energy terms (kcal mol<sup>−1</sup>) (*29*) |
| Hydrogen bonds | MadraX |  |
| Electrostatics | MadraX |  |
| VdW clashes | MadraX |  |
| Polar solvation | MadraX |  |
| Hydrophobic solvation | MadraX |  |
| VdW energy | MadraX |  |
| Backbone entropy | MadraX |  |
| Side-chain entropy | MadraX |  |
| Peptide-bond violations | MadraX |  |
| Rotamer violations | MadraX |  |

**Table S3:** Performance on the double-mutant deep mutational scans. Spearman correlation between the predicted ΔΔ*G* and the measured fitness for the six assays and double-mutant variants used in (*4*) (data from (*35*)). Values for the other methods are a subset of Table 2 of (*4*) and are given as additive/epistatic: additive is the sum of the two predicted single-mutant ΔΔ*G* values, and epistatic is the prediction made on the double mutant directly. For ThermoMPNN, the epistatic value is ThermoMPNN-D. GUESSER (eight-model ensemble) was evaluated on the double mutant directly only. The mean is the unweighted mean over the six assays. *^a^*Retrained on the cDNA training splits of (*13*).

| Method | avGFP | cgreGFP | ppluGFP2 | amacGFP | HIS3 | KRAS | Mean |
| *n* | 12,777 | 10,148 | 15,992 | 11,260 | 1,475 | 22,946 | 74,598 |
|---|---|---|---|---|---|---|---|
| Rosetta | 0.41/0.42 | 0.37/0.34 | 0.29/0.29 | 0.21/0.21 | 0.26/0.26 | 0.37/0.35 | 0.32/0.31 |
| FoldX | 0.46/0.47 | 0.52/0.52 | 0.39/0.39 | 0.38/0.38 | 0.20/0.26 | 0.34/0.34 | 0.38/0.39 |
| ThermoMPNN / ThermoMPNN-D | 0.46/0.40 | 0.40/0.24 | 0.21/0.03 | 0.26/0.16 | 0.28/0.24 | 0.37/0.31 | 0.33/0.23 |
| ThermoMPNN / ThermoMPNN-D<sup>*a*</sup> | 0.48/0.44 | 0.40/0.22 | 0.21/0.06 | 0.28/0.18 | 0.29/0.24 | 0.39/0.31 | 0.34/0.24 |
| Mutate Everything | 0.53/0.49 | 0.50/0.43 | 0.37/0.30 | 0.32/0.27 | 0.27/0.27 | 0.40/0.36 | 0.40/0.35 |
| GUESSER | 0.44 | 0.38 | 0.25 | 0.30 | 0.22 | 0.28 | 0.31 |

**Table S4:** Protein-level flagging across minimum-variant thresholds. Pearson correlation between the mean *σ_e_* and the per-protein Pearson *r* (*p* in parentheses). All MegaScale proteins have enough variants to pass every threshold, so those sets are unaffected.

| Minimum variants per protein | 5 | 10 | 15 | 20 | 30 |
|---|---|---|---|---|---|
| FireProt-HF, proteins | 56 | 42 | 28 | 23 | 19 |
| FireProt-HF, *r* (*p*) | −0.16 (0.25) | −0.41 (0.006) | −0.68 (< 0.001) | −0.64 (0.001) | −0.63 (0.004) |
| PTMUL-D, proteins | 24 | 14 | 8 | 4 | – |
| PTMUL-D, *r* (*p*) | 0.06 (0.78) | 0.42 (0.13) | 0.40 (0.33) | 0.43 (0.57) | – |

**Table S5:** Ablations. Pearson *r* of each configuration, as the mean over four seeds (42–45), with the change relative to the full model in parentheses. All models were retrained on the same graphs and splits as GUESSER. The full-model row is the mean over the same four seeds (± SD), so it differs slightly from the eight-model ensemble in Table 1; differences smaller than about one seed SD should be read as no effect. The last column is the mean of *μ*_fwd_ + *μ*_rev_ on SSYM (kcal mol^−1^; 0 for an antisymmetric model). Full model: MadraX and amino-acid features, physics and epistasis modules, trained on single and double mutations, EDL weight *λ* = 0.05, graph radius 9 Å. ^†^The uncertainty head collapsed (mean *σ* ≈ 200).

| Configuration | MegaScale-S | MegaScale-D | FireProt-HF | SSYM | SSYM-Rev | S669 | PTMUL-D | Fwd + rev |
|---|---|---|---|---|---|---|---|---|
| Full model | 0.693 ± 0.005 | 0.529 ± 0.017 | 0.537 ± 0.019 | 0.611 ± 0.014 | 0.213 ± 0.022 | 0.278 ± 0.023 | 0.380 ± 0.079 | +0.84 |
| Singles only | 0.685 (−0.008) | 0.423 (−0.106) | 0.515 (−0.022) | 0.598 (−0.013) | 0.180 (−0.033) | 0.262 (−0.016) | 0.253 (−0.127) | +0.93 |
| MadraX features only | 0.665 (−0.028) | 0.511 (−0.017) | 0.501 (−0.035) | 0.552 (−0.059) | 0.156 (−0.057) | 0.249 (−0.029) | 0.289 (−0.091) | +0.62 |
| No MadraX features | 0.563 (−0.129) | 0.236 (−0.293) | 0.380 (−0.157) | 0.450 (−0.161) | 0.372 (+0.159) | 0.224 (−0.053) | 0.054 (−0.326) | −0.04 |
| No physics module | 0.691 (−0.002) | 0.504 (−0.025) | 0.542 (+0.006) | 0.598 (−0.013) | 0.189 (−0.023) | 0.286 (+0.008) | 0.391 (+0.011) | +0.86 |
| No epistasis module | 0.693 (−0.000) | 0.517 (−0.012) | 0.538 (+0.001) | 0.575 (−0.036) | 0.239 (+0.027) | 0.288 (+0.010) | 0.415 (+0.035) | +0.58 |
| EDL *λ* = 0.01 | 0.690 (−0.003) | 0.529 (−0.000) | 0.544 (+0.007) | 0.631 (+0.020) | 0.225 (+0.012) | 0.286 (+0.008) | 0.396 (+0.017) | +0.91 |
| EDL *λ* = 0.1 | 0.690 (−0.003) | 0.523 (−0.005) | 0.545 (+0.008) | 0.634 (+0.023) | 0.237 (+0.024) | 0.306 (+0.028) | 0.391 (+0.011) | +0.74 |
| EDL *λ* = 1.0<sup>†</sup> | 0.688 (−0.004) | 0.516 (−0.013) | 0.541 (+0.004) | 0.625 (+0.014) | 0.203 (−0.010) | 0.286 (+0.008) | 0.384 (+0.004) | +0.90 |
| Radius 7 Å | 0.695 (+0.002) | 0.518 (−0.011) | 0.521 (−0.015) | 0.632 (+0.020) | 0.216 (+0.003) | 0.310 (+0.032) | 0.411 (+0.031) | +0.78 |
| Radius 11 Å | 0.692 (−0.001) | 0.518 (−0.011) | 0.542 (+0.006) | 0.579 (−0.033) | 0.198 (−0.014) | 0.316 (+0.038) | 0.350 (−0.030) | +0.69 |
| Radius 13 Å | 0.693 (+0.000) | 0.527 (−0.002) | 0.545 (+0.009) | 0.575 (−0.037) | 0.189 (−0.024) | 0.320 (+0.042) | 0.350 (−0.030) | +0.59 |
| Radius 15 Å | 0.695 (+0.002) | 0.524 (−0.005) | 0.526 (−0.011) | 0.574 (−0.037) | 0.149 (−0.063) | 0.308 (+0.030) | 0.336 (−0.044) | +0.79 |

**Table S6:** Error ranking, calibration, and within-bin filtering across benchmarks. AUCO (0 = oracle, 1 = random; lower is better) and Spearman correlation *ρ* between each measure and the absolute error, for the aleatoric (*σ_a_*) and epistemic (*σ_e_*) uncertainty and the inverse total evidence (1/Φ). ENCE is evaluated on calibrated *s*^∗^*σ_e_* (*s*^∗^ = 1.71, Eq. 2) across deciles of *σ_e_*; *r*_50%_ is Pearson *r* after removing the 50% highest-*σ_e_* predictions within each predicted-ΔΔ*G* bin (full-set *r* in Table 1; 95% protein-bootstrap CI of Δ*r* excludes zero on MegaScale-S, FireProt-HF, and MegaScale-D). Single-mutation benchmarks above the line, double-mutation benchmarks below. Forward mutations, eight-model ensemble. The 95% protein-bootstrap CI of the AUCO difference between *σ_e_* and 1/Φ excludes zero for MegaScale-S, FireProt-HF, and SSYM.

|  |  | AUCO |  |  | *ρ* with \|error\| |  |  |  |  |
| Dataset | *n* | *σ<sub>a</sub>* | *σ<sub>e</sub>* | 1/Φ | *σ<sub>a</sub>* | *σ<sub>e</sub>* | 1/Φ | ENCE | *r*<sub>50%</sub> |
|---|---|---|---|---|---|---|---|---|---|
| MegaScale-S | 28,172 | 0.84 | 0.56 | 0.52 | 0.13 | 0.34 | 0.38 | 0.31 | 0.77 |
| FireProt-HF | 2,578 | 0.81 | 0.64 | 0.56 | 0.17 | 0.28 | 0.34 | 1.17 | 0.64 |
| SSYM | 342 | 0.92 | 0.71 | 0.62 | 0.14 | 0.23 | 0.33 | 0.53 | 0.70 |
| S669 | 669 | 0.87 | 0.75 | 0.71 | 0.09 | 0.19 | 0.21 | 1.12 | 0.32 |
| MegaScale-D | 18,574 | 1.04 | 0.99 | 1.04 | −0.08 | −0.04 | −0.09 | 0.99 | 0.62 |
| PTMUL-D | 536 | 0.98 | 0.95 | 0.89 | −0.02 | 0.01 | 0.05 | 2.70 | 0.33 |

**Table S7:** Burial-dependent driving shifts for the six dominant features. Driving shift Δ = mean attribution to *μ* for single mutations predicted to be destabilizing (*μ* > 1 kcal mol^−1^) minus those predicted to be stabilizing (*μ* < 0) in MegaScale-S (kcal mol^−1^), split by the relative solvent accessibility (RSA) of the mutated site: core (RSA < 0.2; 5,135 destabilizing / 340 stabilizing), boundary (0.2 ≤ RSA < 0.5; 2,014 / 1,988) and surface (RSA ≥ 0.5; 732 / 2,176). Forward mutations, eight-model ensemble means; 95% protein-bootstrap CIs in brackets.

| Feature | Core | Boundary | Surface |
|---|---|---|---|
| Hydrophobicity | +0.70 [0.58, 0.81] | +0.26 [0.20, 0.32] | −0.02 [−0.05, −0.00] |
| Volume | +0.43 [0.34, 0.52] | +0.60 [0.55, 0.65] | +0.69 [0.58, 0.80] |
| VdW Clashes | +0.34 [0.27, 0.40] | +0.12 [0.09, 0.15] | +0.15 [0.10, 0.20] |
| Polar Solvation | +0.31 [0.27, 0.36] | +0.09 [0.08, 0.10] | +0.06 [0.05, 0.08] |
| Hydrophobic Solvation | +0.22 [0.11, 0.36] | +0.01 [−0.03, 0.05] | −0.13 [−0.18, −0.09] |
| VdW Energy | +0.11 [0.07, 0.17] | +0.06 [0.04, 0.08] | −0.03 [−0.06, −0.00] |

